# Release geometry and receptor kinetics shape spatiotemporal striatal dopamine signaling

**DOI:** 10.64898/2026.12.23.776340

**Authors:** Carlos Antolín, Lars Hunger, Arvind Kumar, Robert Schmidt

**Affiliations:** Faculty of Computer Science, Institute for Neuroinformatics, Ruhr-Universität Bochum, Bochum, Germany; Independent Researcher; Division of Computational Science and Technology, School of Electrical Engineering and Computer Science, KTH Royal Institute of Technology, Sweden; Science for Life Laboratory, Solna, Sweden

## Abstract

Dopamine is commonly modeled as a temporally varying scalar signal, yet how extracellular dopamine dynamics arise from striatal tissue architecture and how they are converted to receptor occupancy remains unclear. We developed a three-dimensional reaction-diffusion model of the dorsal striatum in which both dopamine release sites and transporter-mediated reuptake were anchored to dopaminergic axonal arbors. We incorporated D1 and D2 receptor binding under two contrasting kinetic regimes (fast and slow) spanning the range of published estimates. The resulting extracellular dopamine field was strongly heterogeneous, with local mean concentration and temporal variability organized by distance to release sites. Diffusion and reuptake acted as a position-dependent low-pass filter, attenuating rapid fluctuations with increasing distance from release sites. A population burst increased mean dopamine concentration and temporal variability across the tissue while reducing the diversity of local dopamine regimes and strengthening their association with release-site geometry. Receptor kinetics determined which features of the extracellular field were preserved in receptor occupancy. Under fast kinetics, D1 receptor occupancy more closely tracked instantaneous dopamine dynamics, whereas D2 receptors more strongly reflected temporally averaged dopamine concentrations. Under slow kinetics, both receptor types exhibited similar spatial occupancy patterns that were more closely aligned with release-site geometry and less responsive to burst activity. Receptor occupancy thus reflects a kinetically filtered readout of a structured extracellular field rather than a single global dopamine concentration. Consequently, the same pattern of dopamine release may generate distinct receptor occupancy dynamics across dendritic compartments of a single striatal neuron.

## Introduction

Dopamine (DA) plays a central role in the regulation of motor behavior, reward-related learning, and motivation through widespread projections of DAergic (dopaminergic) neurons in the substantia nigra (pars compacta) and ventral tegmental area to the striatum. Understanding how DA contributes to neural processing remains challenging because its signaling system differs fundamentally from conventional synaptic neurotransmission. Whereas neurotransmitters such as glutamate or GABA primarily act through anatomically well-defined synapses, DA is released predominantly from extracellular varicosities distributed along extensive axonal arbors [1]. Following release, DA diffuses through the extracellular space, is removed by DA transporters (DAT) and other clearance mechanisms, and binds to receptors that may be located several micrometers away from the release site. Consequently, the signal available to striatal neurons emerges from the interaction of release, diffusion, reuptake, and receptor binding rather than from transmission at individual synapses.

The complexity of the DA signaling system has motivated the development of influential conceptual and computational frameworks. Most prominently, DA cell activity has been interpreted as a reward prediction error signal within reinforcement learning theories, providing a scalar teaching signal during reward-related learning [2, 3, 4, 5, 6]. Alternative accounts have emphasized roles in incentive salience [7], motivation [8, 9], or action vigor [10, 11]. While these frameworks have generated testable hypotheses and advanced our understanding of DA function, they generally operate at a level of description that abstracts away many of the biophysical and anatomical details of DA transmission. As a result, the DA system is often treated as delivering a single global signal whose magnitude varies over time.

Recent experimental findings challenge this simplified view. Electrophysiological recordings and imaging of DA cell activity reveal heterogeneous representations of sensory, motor, and cognitive variables across DA subpopulations [12, 13, 14], likely due to variety in anatomical connectivity [15]. At the level of DA release, DA sensors have revealed substantial spatial variability in extracellular DA concentration in the cortex across both micrometer and millimeter scales [16]. Furthermore, DA neurons exhibit diverse firing patterns, including tonic activity [17], bursts and pauses [3, 4, 18], and ramping signals, whose effects depend on the synchrony among DA neurons [1]. Together, these findings suggest that DA signaling cannot always be understood as a homogeneous signal broadcast uniformly throughout the striatum.

Computational models have played an important role in identifying properties and functions of DA signals. Earlier studies examined the spatial reach of individual release events and established the importance of diffusion and reuptake mechanisms [19]. More recent reaction-diffusion models have incorporated populations of release sites and realistic extracellular DA clearance mechanisms [20, 21, 22]. In parallel, conceptual frameworks such as the domain-overlap model have emphasized that DA transmission emerges from the collective action of many release sites rather than isolated release events [1]. Moreover, modeling work has shown that a DA signal varying across striatal targets can act as a vector-valued rather than scalar feedback signal, improving learning of continuous, multidimensional outputs [23]. Together, these developments suggest that extracellular DA is more appropriately viewed as a spatially structured field than as a single homogeneous concentration signal, and that this structure may be functionally relevant [24].

A central question is how this structured extracellular DA field is generated and what information it makes available to downstream neurons. At any moment in time, extracellular DA concentration varies across space as a consequence of release-site geometry, diffusion, and reuptake. Regions close to active release sites likely experience different DA dynamics than regions farther away, and these differences evolve continuously as new DA is released and previously-released DA diffuses in the extracellular space. Rather than describing DA signaling in terms of a single concentration value, this perspective treats DA as a spatiotemporal field. For intuition, this field can be visualized as a dynamic DA landscape. Regions of high concentration resemble hills or mountains, whereas regions of lower concentration form valleys and plains. The landscape continuously changes over time as release events create new peaks while diffusion and reuptake reshape the existing structure.

Importantly, extracellular DA is not the final signal available to downstream striatal neurons. DA influences neural activity through receptor binding, and DA receptors therefore sample from the extracellular DA field. At each location in the striatal tissue, the local DA concentration is converted into receptor occupancy through the binding and unbinding kinetics of D1 and D2 receptors (D1R and D2R) [25]. Consequently, striatal neurons access kinetically filtered DA concentration fields. Whether receptor occupancy closely tracks fast, local DA fluctuations or instead reflects a temporally smoothed average depends on the DA receptor kinetics.

In the present study, we use a three-dimensional reaction-diffusion model of the striatum in which DA release sites and DA reuptake are anchored to DA axonal arbors [26]. This allows us to examine how release-site geometry, diffusion, and spatially-specific DA reuptake shape the spatiotemporal structure of the extracellular DA field, and how different receptor kinetic regimes transform this field into D1 and D2 receptor occupancy. Our results link anatomical and physiological properties of DA signals to the extracellular DA field and receptor occupancy, characterizing DA signaling in the striatum.

## Results

To investigate the spatiotemporal organization of DA signaling, we employed a three-dimensional reaction-diffusion model of the extracellular space of the dorsal striatum [20, 27, 22]. The simulated tissue comprised a 100 × 100 × 100 *µ*m^3^ cube discretized into isotropic 1 *µ*m^3^ voxels, comparable in size to the dendritic field of a single medium spiny neuron [28]. DA release occurred at varicosities distributed along reconstructed axonal arbors of 100 DA neurons, while both the local density of release sites and DAT expression were determined by the underlying axonal geometry. Consequently, the spatial organization of both DA release and DAT-mediated uptake emerged directly from the reconstructed axonal anatomy, allowing the extracellular DA field to arise from the geometry of the DAergic projection system rather than from assumed homogeneous source and uptake distributions. Within this volume, extracellular dopamine concentration ([DA]) evolved through DA release, diffusion, DAT-mediated reuptake, and nonspecific clearance. The model therefore generated a spatially heterogeneous extracellular DA field whose organization emerged directly from the anatomy of the DAergic projection system. In addition to extracellular [DA], the model simulated DA binding to D1 and D2 receptors. Receptor binding was not coupled back to the extracellular DA field, as test simulations incorporating this feedback showed only minimal effects on [DA] (see Methods). At each voxel, receptor occupancy evolved according to local [DA] and receptor-specific binding kinetics, yielding spatiotemporal fields of D1- and D2-bound receptors ([D1] and [D2]) alongside the extracellular [DA] field. We first characterize the resulting extracellular DA field before examining how receptor kinetics transform this field into D1 and D2 receptor occupancy.

### Burst activity reshapes the extracellular dopamine field

We simulated spike trains of 100 DA neurons for baseline activity interrupted by a 200 ms long burst in 70% of the DA cells using experimentally constrained firing statistics [12] (firing rates, inter-spike interval statistics, and DA subpopulations; Table 3). During baseline activity the model produced a global mean extracellular [DA] of 49 nM, which increased to up to ∼220 nM during the burst (Fig. 1A). These model [DA] values lie within the range of previously reported values for both baseline (∼10–20 nM [22], 82 ± 6 nM [29]) and phasic burst activity (210 ± 10 nM [30]). The global mean [DA] followed the population firing rate of the DA neurons, although the decline following burst termination was noticeably slower than the decrease in firing rate, reflecting low-pass filtering introduced by DA diffusion and clearance.

**Figure 1:**
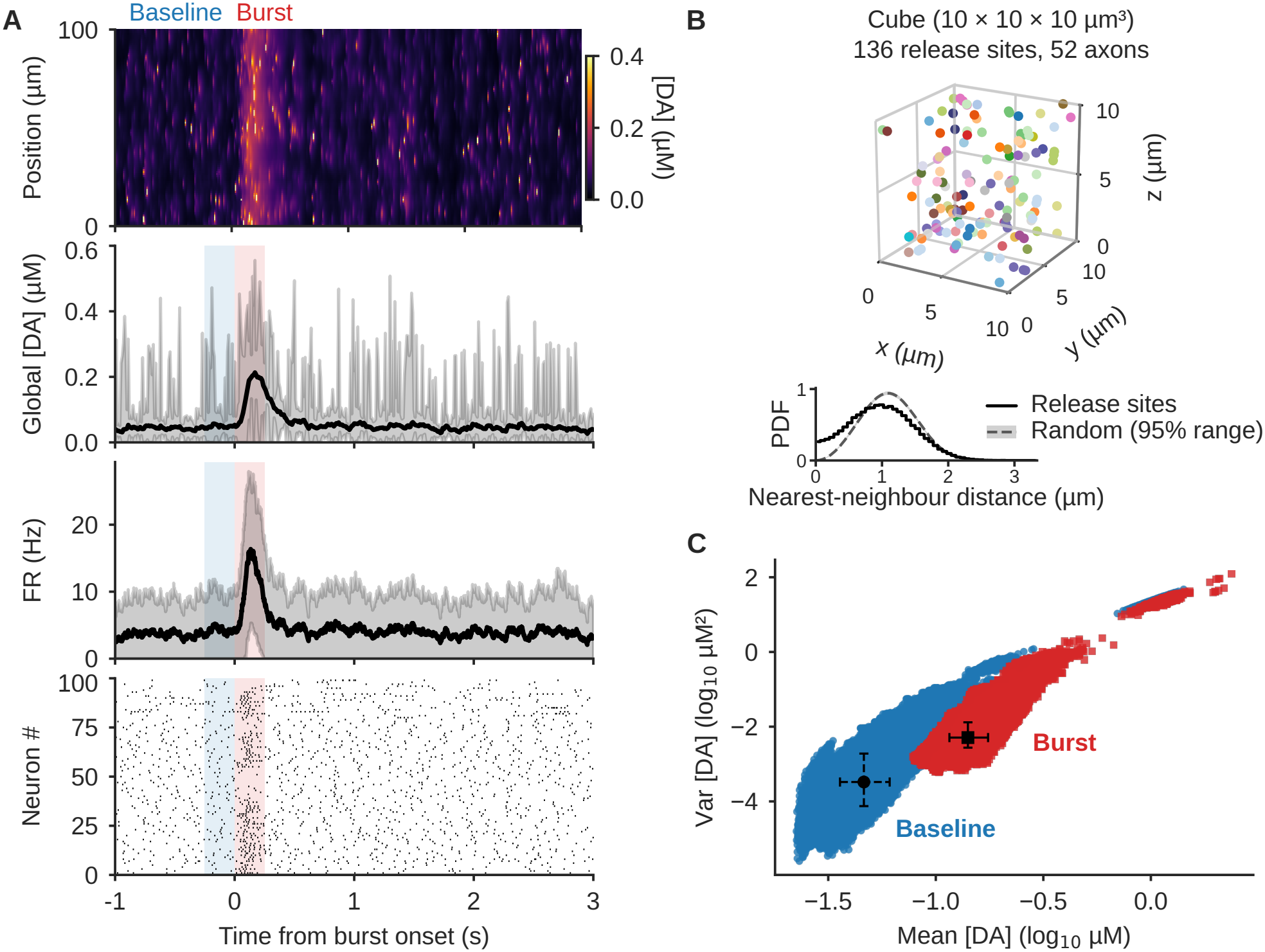
The extracellular dopamine landscape is spatially heterogeneous and state-dependent. **(A)** Space-time plot of [DA] along a line through the tissue, illustrating the formation and decay of release-driven concentration peaks and the global increase at burst onset. Below: mean global DA concentration over time, population mean firing rate, and spike raster of the simulated DA neurons. Grey bands: ±SD across voxels (global [DA]) and across neurons (firing rate). Shaded regions mark the baseline (blue) and burst (red) analysis windows used throughout. **(B)** Release sites in a cube (∼0.123 µm*^−^*^3^ full volume) of 10 µm side length, coloured by axon (136 sites, 52 axons). Below, nearest-neighbour distance versus random placement (grey, 95% range). Release sites are more clustered than random (*R*_CE_ = 0.88). **(C)** Per-voxel mean-variance [DA] in log_10_-log_10_ space during baseline (blue) and burst (red) epochs. Individual voxels are shown as dots; black markers give the population median with bars spanning the 10th to 90th percentile range of mean and variance (circles with dashed bars, baseline; squares with solid bars, burst). The scatter reveals a dominant voxel cluster with sparse satellite populations. Burst firing drives a coordinated shift of the entire voxel population toward higher mean and variance.

Firstly, we visualized a one-dimensional section through the simulated tissue from 1 s before to 3 s after burst onset (Fig. 1A). The resulting space-time plot revealed highly localized and transient [DA] peaks at active release sites, which subsequently spread into the surrounding tissue by diffusion, generating steep concentration gradients between release sites and more distant regions. Importantly, individual release events remained clearly distinguishable throughout the burst despite the elevated global [DA], indicating that burst activity increased the extracellular DA field without homogenizing its spatial structure (Supplementary Fig. 1, Supplementary Movie 1).

The spatial distribution of these release events was constrained by the underlying axonal geometry. A comparison of the nearest-neighbour distances between release sites and those expected from random placement showed that release sites were more clustered, as indicated by a Clark–Evans ratio (*R*_CE_ = 0.88 *<* 1, Fig. 1B).

Secondly, we quantified the extracellular DA field by summarizing the temporal statistics of each voxel. Specifically, for each voxel *i*, we computed the time-averaged [DA], *µ_i_*= *E_t_*([DA]*_i_*(*t*)), and its temporal variance, 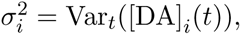 where the expectation and variance were calculated separately over two 250 ms analysis windows: a baseline window (*t* ∈ [−250, 0] ms) immediately preceding burst onset and a burst window (*t* ∈ [0, 250] ms) beginning at burst onset (*t* = 0; shaded regions in Fig. 1A). The pair 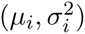 provides a compact description of the local DA regime, capturing both the typical extracellular [DA] and the magnitude of its temporal fluctuations. Across all voxels, these pairs define the empirical distribution of local DA regimes within the tissue, which we visualized as a mean-variance scatter plot with each voxel contributing one point for the baseline and burst windows (Fig. 1C).

The distributions exhibited a dense central cluster containing the majority of voxels together with a sparse population of satellite voxels at higher mean concentrations and temporal variances (Fig. 1C). These satellite voxels originated predominantly from regions close to DA release sites, where repeated nearby release events produced elevated local DA concentrations and larger temporal fluctuations. Thus, the mean-variance representation captures the diversity of local DA regimes arising from the interaction of release-site geometry and the temporal pattern of DA release.

The baseline and burst distributions occupied distinct regions of the log_10_ mean-variance space and exhibited different shapes. Relative to baseline, the burst distribution was shifted towards higher mean [DA] and larger temporal variance while simultaneously becoming narrower along both axes. These four properties have distinct biological interpretations. A horizontal shift reflects a global increase in extracellular [DA], whereas a vertical shift reflects a global increase in the temporal variability experienced by individual voxels. The horizontal spread quantifies spatial heterogeneity in mean [DA], whereas the vertical spread quantifies spatial heterogeneity in temporal variability. Thus, the compression of the burst distribution indicates that, although burst activity elevated extracellular DA and increased temporal fluctuations throughout the tissue, different tissue regions became more similar both in their average [DA] and in the magnitude of their temporal fluctuations. Importantly, this does not imply that the extracellular DA field became homogeneous. Rather, burst activity compressed the diversity of local [DA] regimes while preserving the underlying spatial structure evident in the spatial slices (Supplementary Fig. 1).

### Release-site geometry organizes local dopamine regimes

To determine what governs a voxel’s position within the distribution of local DA regimes, we coloured the mean-variance representation by the local density of DA release sites (Fig. 2A). Release-site density exhibited a clear spatial organization within the distribution. Voxels with few nearby release sites occupied the low mean/low variance region, whereas voxels with increasing release-site density progressively shifted towards higher mean concentrations and larger temporal variability. This organization was present during both baseline and burst activity, indicating that release-site geometry provides the scaffold underlying local DA regimes across activity states. This relationship was confirmed by analysing [DA] as a function of distance to the nearest release site (Fig. 2B). Mean [DA] decreased monotonically with distance in both states, and the burst increased absolute differences between distances, amplifying rather than abolishing the gradients set by release-site geometry.

**Figure 2:**
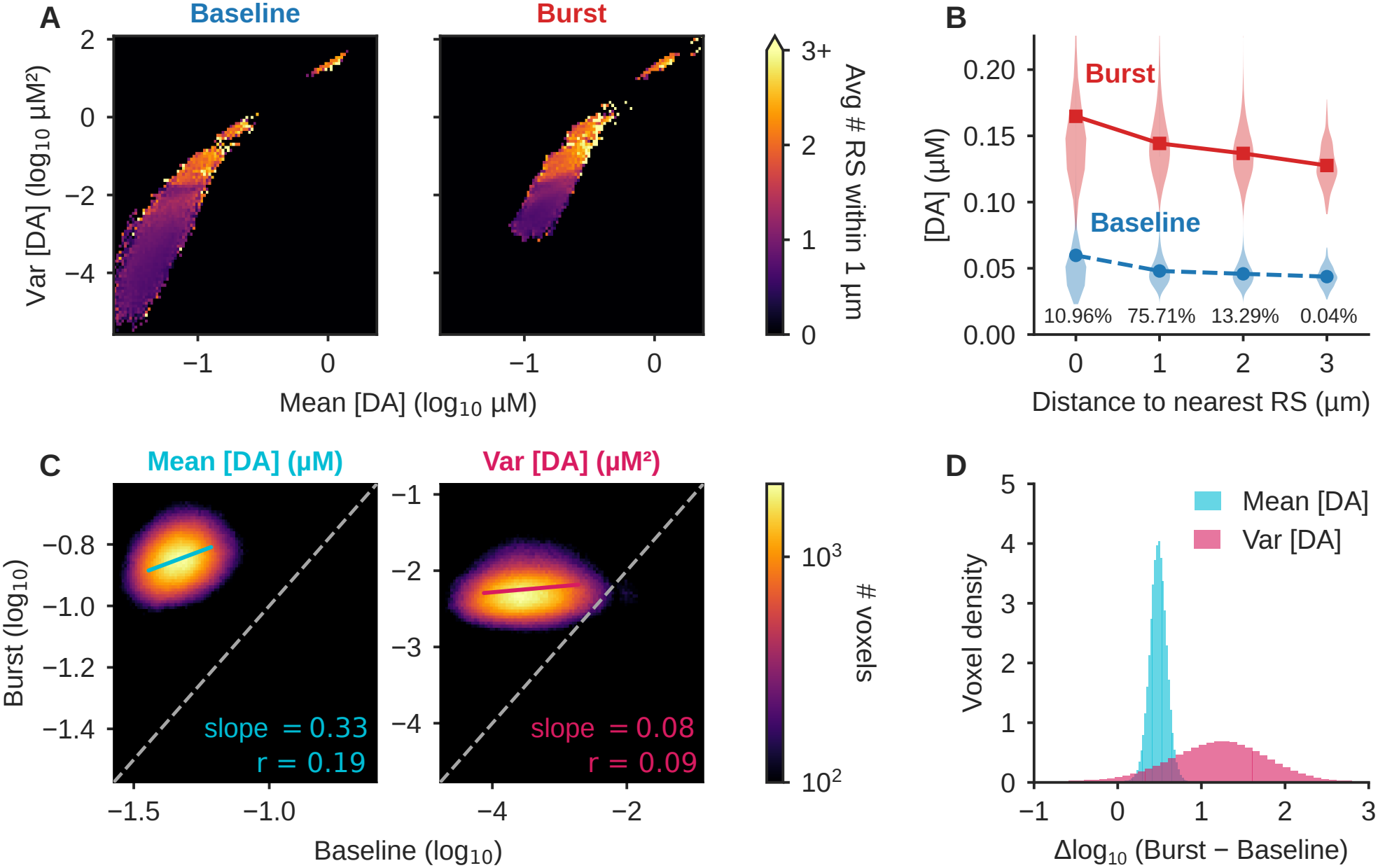
Release-site geometry organises the spatial structure of the dopamine landscape. **(A)** Per-voxel mean-variance [DA] during baseline (left) and burst (right), colored by local release site (RS) density. Voxels with higher density occupy higher mean and variance in both states, indicating a spatial organization anchored to release-site geometry. **(B)** Violin plots of [DA] as a function of distance to the nearest release site during baseline (blue) and burst (red). Mean concentration decays monotonically with distance in both states; the burst increases absolute differences between distances. Numbers below each violin indicate the fraction of voxels in each distance bin. **(C)** Per-voxel burst versus baseline density scatter for mean [DA] (left) and variance (right); dashed line indicates identity. Correlations are weak (mean, *r* = 0.19; variance, *r* = 0.09), as between two consecutive baseline windows (Supplementary Fig. 2), but the burst compresses the distribution, mainly in variance. Orthogonal regression fits are shown with slopes (mean: 0.33, variance: 0.08). **(D)** Distributions of burst-minus-baseline differences for mean and variance. Both are approximately Gaussian, indicating a coherent population-wide shift (mean shift: 0.48; variance shift: 1.19; log_10_ units).

We next asked whether burst activity simply rescales these geometry-defined local DA regimes. Under such a model, the burst would shift the distribution of local regimes in log_10_ space without changing its spread. Alternatively, a complete reorganization would be expected to show no correspondence with baseline. Instead, burst and baseline values were weakly correlated across voxels (mean, *r* = 0.19; variance, *r* = 0.09; Fig. 2C), consistent with partial spatial correspondence imposed by the release-site geometry. These correlations were comparable to those between two consecutive baseline windows (mean, *r* = 0.18; variance, *r* = 0.09; Supplementary Fig. 2), indicating that the state of individual voxels fluctuates from window to window. More clearly, the burst changed the shape of the distribution: its spread was conserved between baseline windows (SD ratio: mean, 1.02; variance, 1.03) but compressed during the burst (SD ratio: mean, 0.77; variance, 0.57). This compression was particularly pronounced for temporal variance. Moreover, the shallow orthogonal regression slope (0.08; Fig. 2C) indicated that burst variance depended only weakly on baseline variance. Notably, the upper end of the variance distribution remained similar between baseline and burst, while the remainder of the distribution shifted towards higher values (Fig. 2A). This pattern suggests a ceiling-like constraint on local temporal variance. The distributions of burst-induced changes (Fig. 2D) were shifted almost entirely towards positive values for both mean [DA] and temporal variance, indicating that burst activity elevated [DA] and increased temporal fluctuations across most of the tissue.

Consistent with an increased contribution of release-site geometry during burst activity, the Pearson correlation between mean [DA] and release-site density was similar in two consecutive baseline windows (−500 to −250 ms, *r* = 0.06; −250 to 0 ms, *r* = 0.07) but nearly doubled during the burst (0 to 250 ms, *r* = 0.13; 95% range of the increase, 0.056–0.065; Supplementary Fig. 3). Thus, increased DA release during the burst strengthens the association between release-site geometry and the spatial distribution of extracellular DA, reflecting the cumulative contribution of repeated release events (Supplementary Fig. 3). Together, these results show that burst activity does not simply scale the baseline field but reorganizes local DA regimes and increases their dependence on release-site geometry.

To disentangle the contributions of release-site organization and DAT-mediated reuptake to this spatial dependence, we decoupled the two components in control simulations (Methods). Because axonal geometry enters the model twice, through the positions of release sites and through DAT-mediated reuptake, we independently manipulated each component. Randomly placed release sites left the distance of voxels to the nearest release site almost unchanged, but were less clustered than arbor-based sites, and each 10 µm cube received release sites from substantially more axons (Supplementary Fig. 4). With spatially homogeneous reuptake and unchanged release sites, voxels close to release sites reached higher [DA] and receptor occupancy and distant voxels lower values, so that homogeneous reuptake strengthened the differences between distance classes (Supplementary Fig. 5A,B). Random placement of release sites had the opposite effect: it raised the lowest and lowered the highest local values, making the field more homogeneous (Supplementary Fig. 5C,D). Other properties, including the spatial power spectrum, the burst-induced shift and compression of local regimes, the coupling to release-site density and the receptor-specific readout, remained similar in both conditions (Supplementary Table 1). Thus, axon-weighted reuptake attenuates rather than creates the dependence of [DA] on distance to release sites, whereas the arbor-based organization of release sites broadens the range of local DA regimes.

### Diffusion couples local dopamine regimes across space and time

The local DA regimes described above summarize the temporal statistics of individual voxels. We next asked how these local regimes are organized across space and time within the structured extracellular DA field. While release-site geometry determines where DA enters the tissue, diffusion and reuptake shape how these local signals spread and interact across neighboring regions.

First, we characterized the spatial organization of the [DA] field across length scales with its spatial power spectral density: the power of [DA] fluctuations across the whole tissue volume as a function of spatial frequency *k* (inverse length scale), averaged over all directions and over the frames of each window (see Materials and Methods). It had an approximate linear shape in log-log space over the spatial frequencies in both baseline and burst conditions (Fig. 3A). A linear fit of the two power spectral densities yielded higher overall power (higher y-axis offset) and a steeper spectral slope during burst (−0.96 at baseline compared to −1.34 during burst). The higher overall power reflects greater spatial variance in [DA] during the burst, corresponding to larger concentration differences across spatial locations, in line with the analyses above. The steeper spectral slope indicates that power at low spatial frequencies increased more strongly than power at high spatial frequencies. Thus, although fine-scale spatial structure remained present during burst activity, larger-scale spatial variations became relatively more prominent. These broad variations likely arise from the simultaneous activation of many release sites and the resulting overlap of neighboring diffusion fields, which produces larger contiguous regions of elevated extracellular [DA].

**Figure 3:**
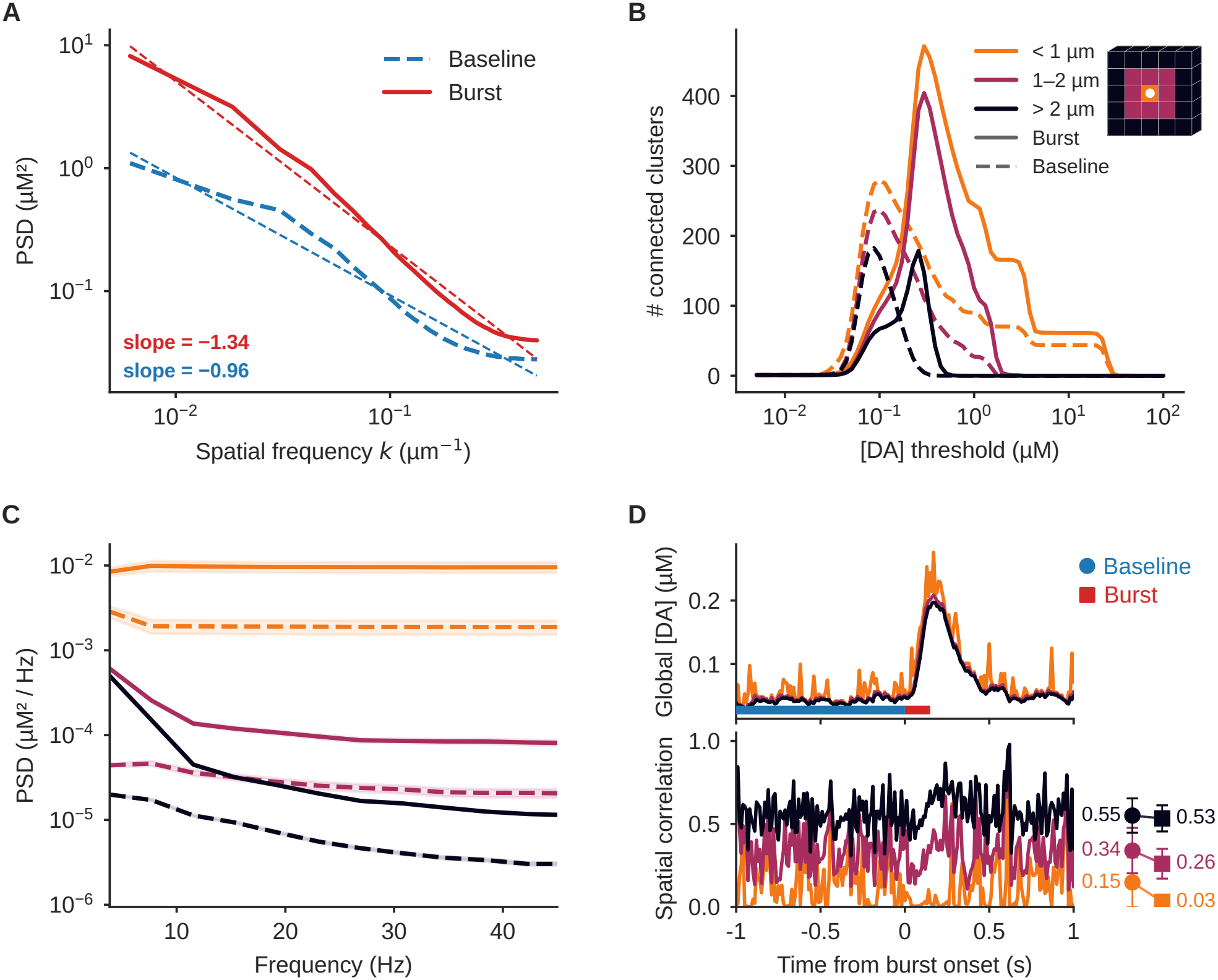
Coupled release, diffusion and clearance generate a spatially structured temporal-filtering landscape. **(A)** Radially averaged spatial power spectral density of the [DA] field during baseline and burst. The spectrum decays approximately linearly in log-log space over the resolved range of spatial wavenumbers, with a steeper slope during the burst (−1.34 versus −0.96). Burst activity steepens the spectral slope, redistributing power toward lower wavenumbers and larger spatial structures. **(B)** Number of connected clusters as a function of [DA] threshold, shown separately for proximal(orange), intermediate (purple), and distal (black) voxels during baseline (dashed) and burst (solid). At low thresholds the field forms large connected domains; at high thresholds only near-release site voxels remain as isolated hotspots. Burst sharpens fragmentation at intermediate thresholds. **(C)** Temporal power spectral density of the [DA] signal by distance class during baseline (dashed) and burst (solid). Proximal voxels (orange) show elevated spectral power across a broad frequency range, an approximately flat broadband spectrum reflecting continuous local release-driven perturbations. Distant voxels (black) exhibit a steep high-frequency decay, consistent with diffusion acting as a spatially graded low-pass filter. During the burst the low-frequency component in distal regions is selectively amplified. **(D)** Top: global [DA] timecourse decomposed by distance class. Near-release site voxels show large-amplitude excursions during the burst; far-release site voxels show smaller, slower rises. Bottom: frame-to-frame spatial Pearson coherence by distance class. Coherence drops sharply at burst onset, reflecting rapid spatial reorganization.

To further characterize these changes in spatial organization, we quantified the number of contiguous DA domains (clusters) exceeding different [DA] thresholds, separately for voxels at release sites (distance *<* 1 *µ*m), close to release sites (1–2 *µ*m), and further away (*>* 2 *µ*m) (Fig. 3B). At low [DA] thresholds, suprathreshold voxels formed large contiguous domains spanning multiple release sites, resulting in relatively few clusters. As the threshold increased, these domains progressively fragmented into smaller clusters, causing the cluster count to increase and reach a maximum at intermediate thresholds. At still higher thresholds, only regions immediately surrounding release sites remained suprathreshold, and cluster numbers declined as these high-concentration domains became increasingly sparse. This overall progression was observed in all three distance groups, but the persistence of high-threshold clusters was largely restricted to regions close to release sites.

During burst activity, the same qualitative pattern was preserved but shifted towards higher [DA] thresholds. In addition, the maximum number of clusters increased for voxels at release sites, and high-threshold clusters were more common than during baseline. Together, these results support the interpretation from the spatial power spectra that coordinated release generates broader domains of elevated extracellular DA while simultaneously preserving localized high-concentration regions around release sites.

Second, we examined how diffusion and reuptake shape the temporal dynamics of the extracellular DA field at different distances from release sites. To this end, we determined the temporal power spectral density of the [DA] signal, averaged across voxels within the three release-site distance groups during baseline and burst activity (Fig. 3C). At release sites, the power spectrum was flat (i.e. white noise) under both baseline and burst conditions, indicating that frequent local release events generate fluctuations across a broad range of timescales. In contrast, distal voxels exhibited an attenuation of higher frequencies, demonstrating that diffusion and reuptake act as a low-pass filter on release-driven fluctuations. Thus, spatial position determines not only the mean extracellular [DA] but also the temporal frequencies available locally, with the extracellular DA field transitioning from a broadband regime near release sites to an increasingly low-pass regime at greater distances.

During burst activity, low-frequency power increased predominantly in distal voxels (Fig. 3C), indicating that coordinated DA release preferentially enhanced slow spatiotemporal fluctuations after propagation through the extracellular space. In contrast, the broadband temporal dynamics at release sites were largely preserved. Burst activity therefore not only elevates extracellular [DA] but also redistributes temporal power in a spatially dependent manner, with diffusion selectively amplifying slower temporal components at increasing distances from release sites.

To further quantify these distance-dependent temporal dynamics, we determined the frame-to-frame Pearson correlation of the extracellular DA field separately for each release-site distance group (Fig. 3D, lower panel). During baseline, temporal correlation between consecutive frames again depended on the distance from release sites. Regions close to release sites exhibited the lowest frame-to-frame correlations, reflecting rapid local fluctuations driven by asynchronous release events, whereas more distal regions showed progressively higher correlations due to diffusion-mediated temporal smoothing. Thus, the correlation analysis quantitatively confirms the position-dependent low-pass filtering revealed by the temporal power spectra.

At burst onset, temporal correlation decreased transiently in all distance groups, with the largest reduction occurring near release sites (from 0.15 to 0.03), where coordinated release produced the strongest perturbation of the local extracellular DA field. Following burst onset, the correlations gradually recovered towards baseline. The largest transient change in the spatial pattern therefore occurred close to release sites, whereas distal regions retained comparatively stable temporal dynamics due to the smoothing effects of diffusion and reuptake. Distance-resolved mean [DA] traces (Fig. 3D, upper panel) were consistent with this interpretation, showing large-amplitude, rapidly varying concentration transients near release sites that became progressively smoother with increasing distance. Representative voxel-level [DA] traces further illustrate these distance-dependent temporal dynamics (Supplementary Fig. 6).

### Fast receptor kinetics retain spatial features of the dopamine landscape

Having characterized the extracellular structured [DA] field, we next examined how DA receptor kinetics transform this field into receptor occupancy fields. D1R and D2R occupancy were modeled using a bimolecular binding scheme [25, 22, see Methods] under two contrasting kinetic regimes that bracket the range of published kinetic estimates (see also Discussion). For fast kinetics, receptor binding and unbinding occur on timescales comparable to DA transients (Table 4).

Using the same simulation scenario as above, we examined space-time plots of D1R and D2R occupancy during baseline DA cell activity interrupted by a phasic burst. Both receptor types responded to the burst onset with a rapid increase in bound receptor concentration (Fig. 4A; Supplementary Fig. 7). However, after the burst, the recovery dynamics diverged sharply between the two receptor types. While D1R occupancy returned rapidly toward baseline following burst offset, D2R recovery was substantially slower, reflecting its lower unbinding rate *k*_off_ (Fig. 4A). Thus, although both receptor types sample the same extracellular DA field, they transform it into distinct D1R and D2R occupancy fields.

**Figure 4:**
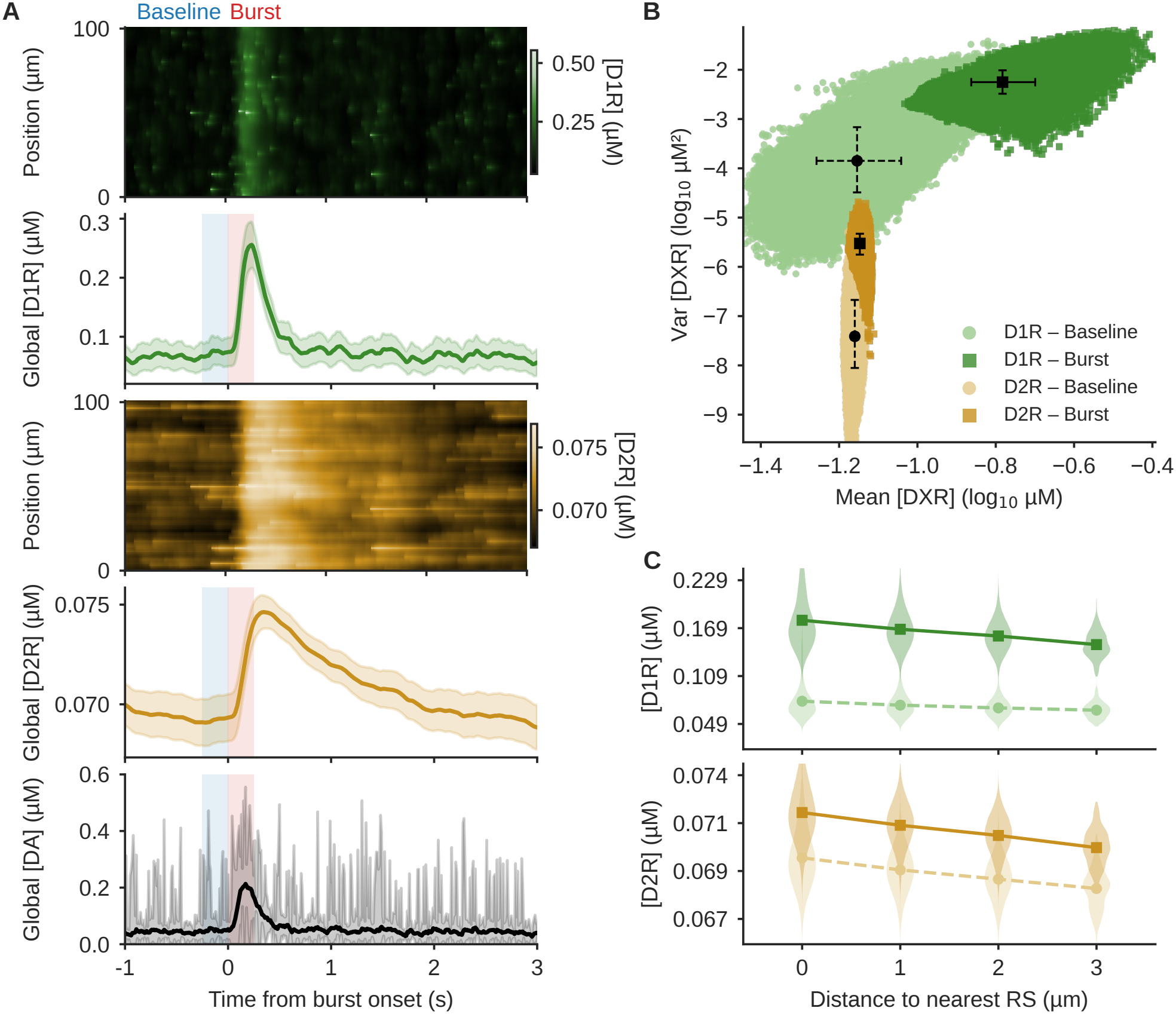
Fast receptor kinetics preserve the local structure of the dopamine field. **(A)** Space-time plots of D1R (top) and D2R (bottom) occupancy under fast kinetics. Adjacent timecourses show mean occupancy for each receptor. Both receptors respond rapidly to burst onset; D1R returns toward baseline promptly, tracking the free [DA] timecourse, while D2R recovery is substantially slower, reflecting its longer integration time constant (Table 4). DA concentration is shown below for reference. **(B)** Per-voxel mean-variance occupancy during baseline and burst for D1R and D2R; black markers give the population median with 10th to 90th percentile bars. D1R spans a wide range of mean occupancy values with clear state-dependent separation, mirroring the heterogeneity of the free field. D2R is compressed along the mean axis, with baseline and burst distributions overlapping in mean and separating primarily in variance, reflecting temporal integration over the slower components of the local field. **(C)** Violin plots of D1R and D2R mean occupancy as a function of distance to the nearest release site during baseline and burst. Both receptors show a monotonic decay with distance, demonstrating that the spatial organization imposed by release-site geometry is preserved through the receptor binding step under fast kinetics.

To characterize the resulting D1R and D2R occupancy fields, we determined for each voxel its mean and variance for and [D2R] during baseline and burst (Fig. 4B), analogous to the analysis of the extracellular DA field (Fig. 1C). The resulting mean-variance distributions differed markedly between the two receptor types. D1R occupancy exhibited near-separated baseline and burst distributions spanning a broad range of mean occupancies across the tissue, indicating that fast D1R kinetics preserve much of the spatial contrast present in the extracellular DA field. In contrast, D2R occupancy was substantially compressed along the mean axis, with considerable overlap between baseline and burst distributions. Thus, despite experiencing the same extracellular DA field, the slower D2R kinetics produce a more spatially homogeneous receptor occupancy field while retaining differences in temporal variability.

Both receptor occupancy fields exhibited a monotonic decrease in mean occupancy with increasing distance from the nearest release site (Fig. 4C), demonstrating that the spatial organization established by release-site geometry is retained after receptor binding under fast kinetic conditions. This spatial organization is preserved alongside the temporal low-pass filtering imposed by receptor binding under both kinetic regimes (Supplementary Fig. 8). However, the contrast between baseline and burst activity remained substantially greater for D1R than D2R occupancy, reflecting the stronger temporal integration produced by the slower D2R unbinding kinetics. Thus, the underlying geometry of the extracellular DA field is retained after receptor binding, whereas receptor kinetics determine how strongly changes in the DA field are expressed in receptor occupancy.

### Slow receptor kinetics produce persistent receptor occupancy fields

We next asked how the same DA field is represented when receptor kinetics are slow [25]. Space-time plots under slow kinetics revealed a qualitatively different occupancy field from the fast regime (Fig. 5A; Supplementary Fig. 7). Instead of tracking rapid fluctuations in the extracellular DA field, both receptor occupancy fields integrated DA over extended time periods, producing spatially persistent occupancy patterns. Consequently, neither receptor type returned to baseline within the simulated time window following the burst.

**Figure 5:**
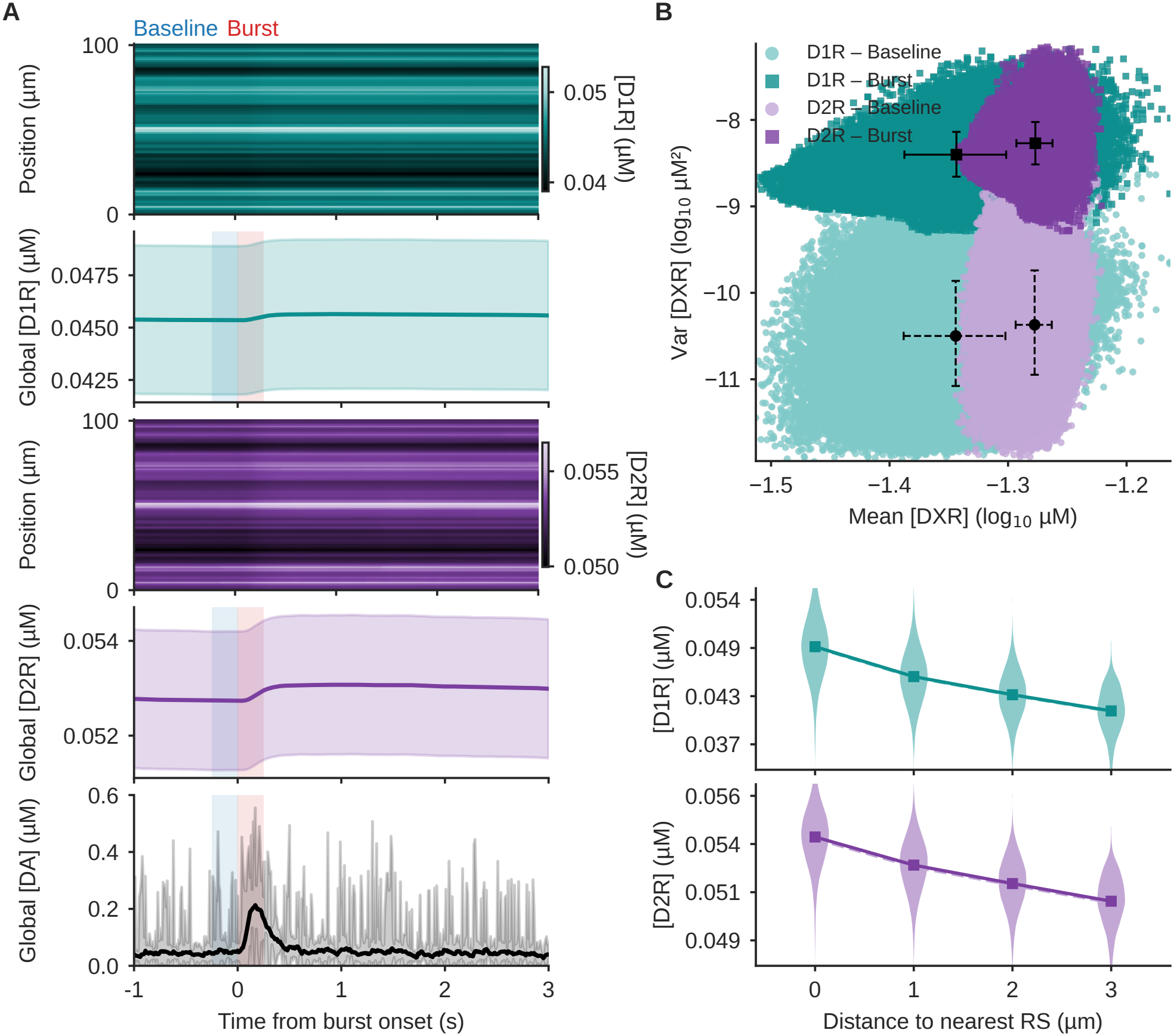
Slow receptor kinetics freeze occupancy into the cumulative dopamine history. **(A)** Space-time plots of D1R (top) and D2R (bottom) occupancy under slow kinetics. In contrast to the punctate, dynamically updating structure of the fast regime (Fig. 4A), both receptors show continuous spatial streaks of persistently elevated bound concentration reflecting temporal accumulation of binding events in high-DA neighbourhoods. Neither receptor recovers toward baseline within the simulated window. DA concentration is shown below for reference. **(B)** Per-voxel mean-variance occupancy during baseline and burst for D1R and D2R; black markers give the population median with 10th to 90th percentile bars. The baseline-to-burst transition is expressed almost entirely as a variance increase with minimal change in mean. D1R and D2R occupy different mean ranges, reflecting their different affinities, but within each receptor the burst does not produce a mean separation comparable to that under fast kinetics (Fig. 4B). **(C)** Violin plots of D1R and D2R mean occupancy versus distance to the nearest release site during baseline and burst. The monotonic decay with distance is preserved under slow kinetics, demonstrating that cumulative DA exposure remains highest in near-release site voxels regardless of kinetic regime.

Slow receptor kinetics also fundamentally altered the mean-variance organization of the receptor occupancy fields (Fig. 5B). Under slow kinetics, D1R and D2R occupancy fields were primarily separated by their mean occupancy, reflecting their different binding parameters. In contrast to the fast kinetic regime, burst activity produced only minor changes in mean occupancy but substantially increased temporal variance. Thus, slow kinetics largely suppress the representation of rapid changes in the extracellular DA field while preserving the underlying differences between receptor types.

Consistent with the fast kinetic regime, mean receptor occupancy decreased monotonically with increasing distance from the nearest release site (Fig. 5C), indicating that release-site geometry remains the dominant determinant of the spatial organization of the receptor occupancy fields. However, the differences between baseline and burst activity were greatly attenuated, demonstrating that slow receptor kinetics strongly integrate extracellular DA over time and therefore reduce the representation of transient changes in the DA field.

Thus, receptor kinetics primarily determine how rapidly receptor occupancy landscapes respond to changes in the extracellular DA field, while the underlying spatial organization remains governed by release-site geometry.

### Receptor kinetics determine the preservation of extracellular DA field structure

To compare how fast and slow receptor kinetics preserve changes in the extracellular DA field, we analysed the per-voxel transition from baseline to burst activity together with the spatial correlation structure of the resulting receptor occupancy fields (Fig. 6).

**Figure 6:**
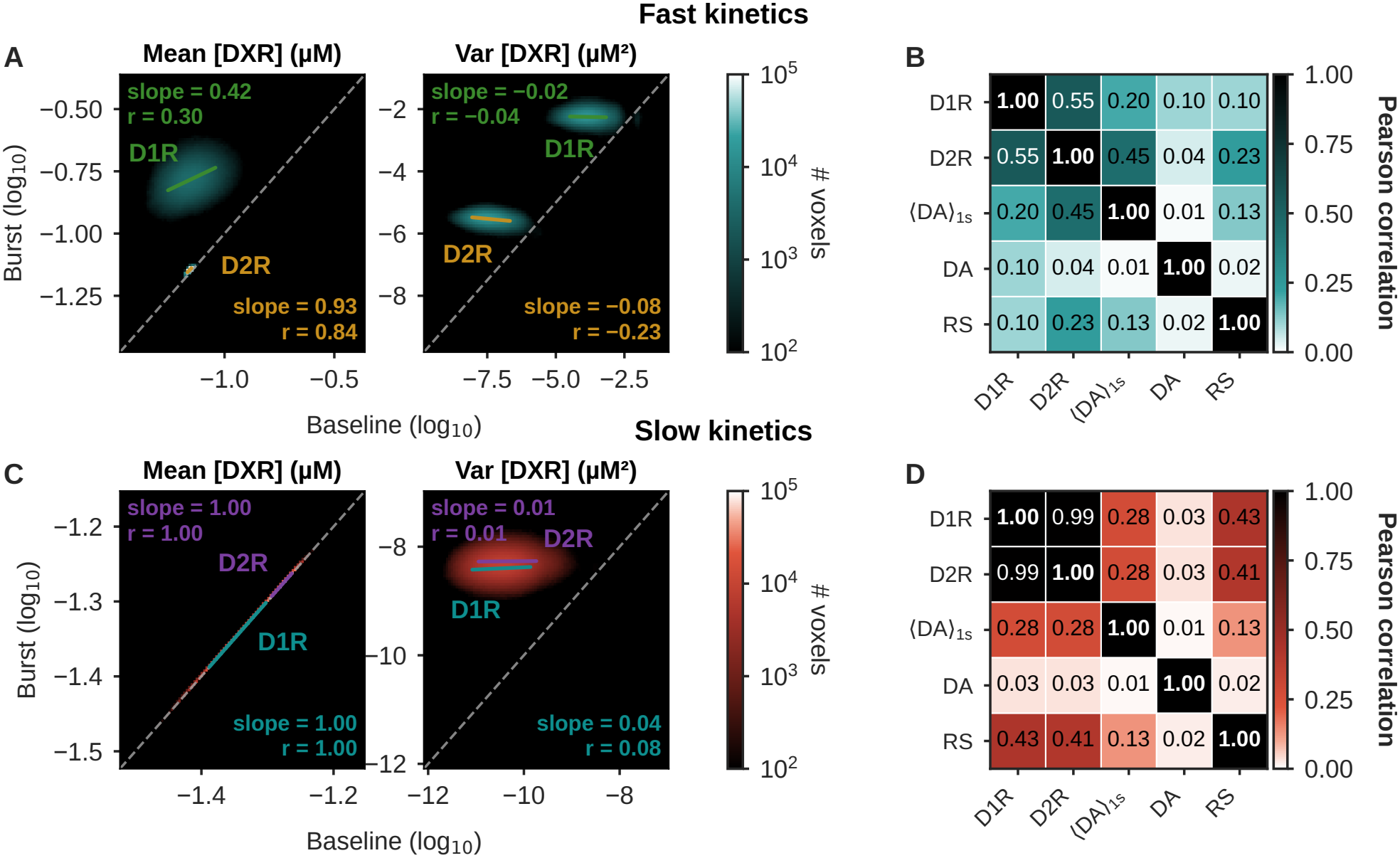
Receptor kinetics determine the preservation of the dopamine structure. Each row shows one kinetic regime. The left panel of each row is a per-voxel burst-versus-baseline density scatter, comprising mean occupancy (left sub-panel) and variance (right sub-panel); the right panel is the Pearson correlation matrix between five spatial maps at burst onset: D1R occupancy, D2R occupancy, instantaneous [DA], the preceding 1 s temporal mean of [DA], and local release site density. Dashed lines indicate identity. **(A)** Fast kinetics, burst-versus-baseline scatter. D1R mean occupancy (left) increases in a voxel-dependent manner mirroring the [DA] field transition (Fig. 2A), while D2R shows negligible state-dependent change. Variance (right) compresses for both receptors. **(B)** Fast kinetics, correlation matrix. D1R correlates more with instantaneous [DA] than D2R does, whereas D2R correlates more strongly with the preceding 1 s mean [DA], indicating that the faster filter retains more of the instantaneous structure of the [DA] field. **(C)** Slow kinetics, burst-versus-baseline scatter. Mean occupancy (left) rises proportionally across all voxels for both receptors, with no voxel-dependent structure in the shift. Variance (right) again shows compression. **(D)** Slow kinetics, correlation matrix. D1R and D2R occupancy maps are near-identical despite the affinity difference, both correlating primarily with the 1 s temporal mean [DA] field rather than the instantaneous concentration, while correlating more strongly with the RS-geometry.

Under fast kinetics, the baseline-to-burst transition differed markedly between the two receptor types (Fig. 6A, left). D1R occupancy showed reorganization between baseline and burst, with only a weak correlation between baseline and burst mean occupancy (orthogonal slope = 0.420, Pearson *r* = 0.300). In contrast, D2R occupancy exhibited a much stronger baseline-to-burst correlation (slope = 0.926, Pearson *r* = 0.839), indicating that D2R occupancy changed more uniformly across the tissue. Thus, fast D1R kinetics preserve more of the local reorganization of the extracellular DA field, whereas D2R occupancy reflects a temporally integrated version of the same field.

A similar analysis of the temporal variance (Fig. 6A, right) revealed a strong compression of the variance distributions for both receptor types, with burst activity producing narrower distributions than during baseline. In addition, the per-voxel variance exhibited essentially no correlation between baseline and burst for either receptor type (D1R: slope = −0.018, Pearson *r* = −0.042; D2R: slope = −0.083, Pearson *r* = −0.234), indicating that local temporal fluctuations are extensively reorganized during the burst.

To directly compare which features of the extracellular DA field are preserved by each receptor type, we analysed pairwise spatial correlations between the D1R and D2R occupancy fields, the instantaneous extracellular [DA] field, the [DA] field averaged over 1 s time windows, and the release-site density map (Fig. 6B). D1R occupancy was more strongly correlated with the instantaneous extracellular DA field (*r* = 0.10) than D2R (*r* = 0.04), indicating that fast D1R kinetics retain much of the instantaneous spatial structure of the extracellular DA field. In contrast, D2R occupancy exhibited the opposite pattern, correlating more strongly with the 1 s mean (*r* = 0.45) than D1R (*r* = 0.20). Thus, even under the same fast kinetic regime, D1R and D2R occupancy preserve different temporal components of the extracellular DA field, with D1R preferentially reflecting faster spatial structure and D2R emphasizing temporally integrated DA exposure.

Under slow receptor kinetics, the baseline-to-burst transition was almost entirely preserved at the level of individual voxels (Fig. 6C, left). For both receptor types, baseline and burst mean occupancies were almost perfectly correlated (D1R: slope = 1.000, Pearson *r >* 0.9999; D2R: slope = 1.001, Pearson *r* = 0.9998), indicating that burst activity produced an almost uniform increase in receptor occupancy without appreciable reorganization of the spatial occupancy fields. Thus, unlike fast kinetics, slow kinetics largely suppress the spatial reorganization associated with the extracellular DA field.

The temporal variance showed a similar compression for both receptor types (Fig. 6C, right), with markedly narrower variance distributions during burst than baseline (burst-to-baseline standard-deviation ratios: D1R = 0.42, D2R = 0.40). In addition, baseline and burst variances were only very weakly correlated for D1R (slope = 0.040, Pearson *r* = 0.079) and not significantly correlated for D2R (slope = 0.007, Pearson *r* = 0.014, 95% CI −0.002 to 0.030), indicating that the remaining temporal fluctuations are extensively reorganized despite the stable mean occupancy fields.

The pairwise correlation analysis further demonstrated the convergence of the D1R and D2R occupancy fields under slow kinetics (Fig. 6D). The two receptor occupancy fields became almost identical (*r* = 0.99), while both exhibited only weak correlations with the instantaneous extracellular DA field (D1R: *r* = 0.03; D2R: *r* = 0.03). Instead, both receptor types showed similar correlations with the 1 s mean DA field (D1R: *r* = 0.28; D2R: *r* = 0.28) and substantially stronger correlations with the release-site density map than under fast kinetics (D1R: *r* = 0.43; D2R: *r* = 0.41). Thus, under slow kinetics, receptor occupancy is determined primarily by the long-term average DA exposure and the underlying geometry of the DAergic arbor, largely eliminating the receptor-specific differences observed under fast kinetics. Slow receptor kinetics therefore suppress receptor-specific differences in the occupancy fields by strongly integrating the structured extracellular DA field over time.

To summarize how receptor kinetics transform the structured extracellular DA field, we compared the mean-variance distributions of the [DA], D1R, and D2R fields across both kinetic regimes (Fig. 7). The extracellular DA field exhibited the broadest distributions and the clearest separation between baseline and burst activity, indicating that local DA regimes readily distinguish the two activity states. Under fast receptor kinetics, both D1R and D2R occupancy fields largely preserved this separation, although D2R occupancy exhibited reduced spatial contrast due to greater temporal integration. In contrast, under slow kinetics, baseline and burst activity produced only small changes in mean occupancy, with differences between activity states being expressed primarily through temporal variance. Consequently, the local occupancy state of an individual voxel became a much less reliable indicator of the underlying activity state.

**Figure 7:**
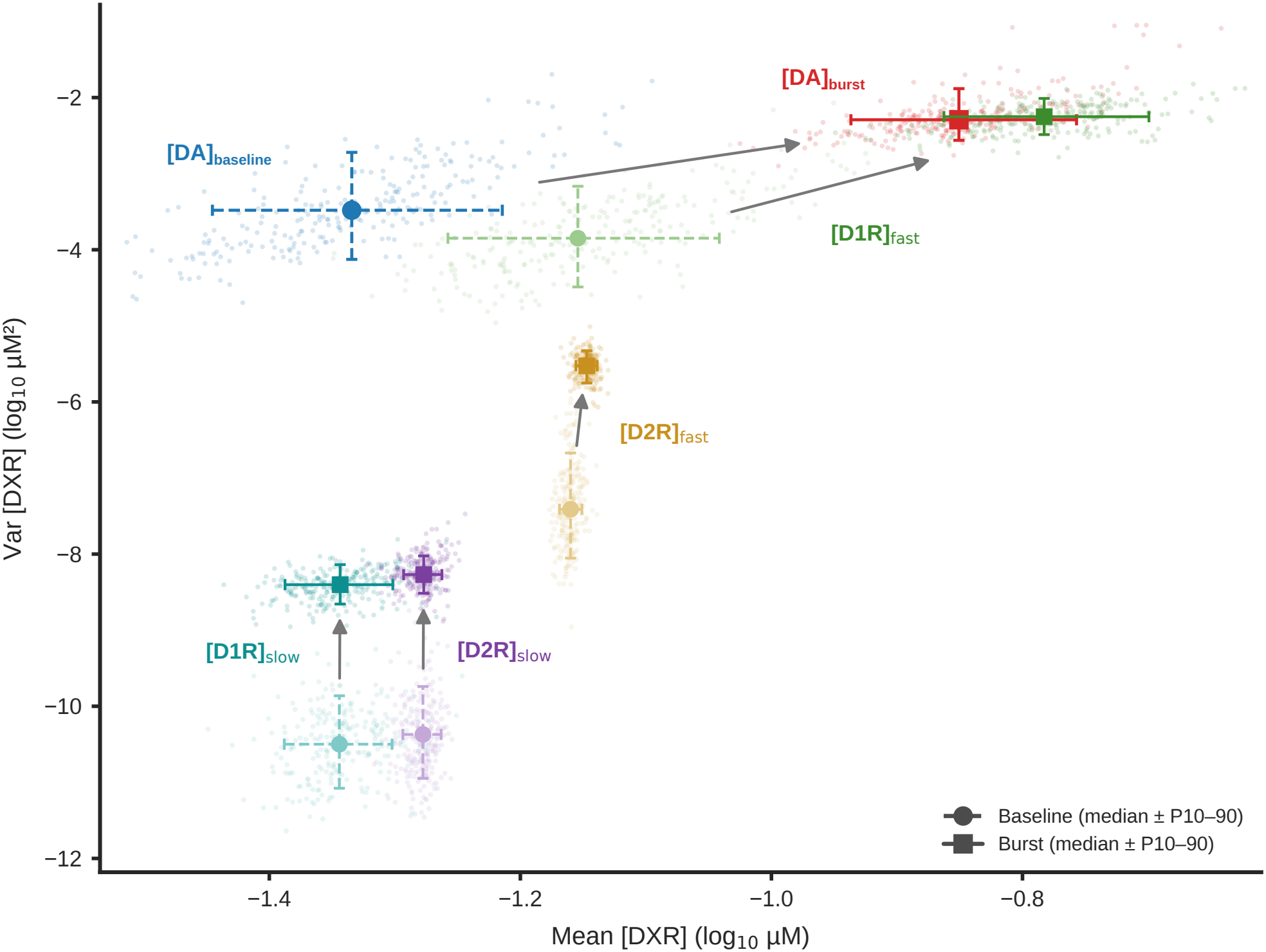
Receptor kinetics control how much of the dopamine landscape is transmitted to receptor occupancy. Per-voxel distributions in log_10_ variance versus log_10_ mean space for the [DA] field and D1R and D2R occupancy under fast and slow kinetics. Markers show population medians with 10th–90th percentile ranges (circles with dashed bars, baseline; squares with solid bars, burst); faint points show a random voxel subsample. Arrows indicate the baseline-to-burst transition. Fast kinetics preserve occupancy differences across field regions, whereas slow kinetics compress the occupancy range, with burst-related changes expressed primarily as increased variance rather than mean separation.

Thus, receptor kinetics determine how faithfully the spatiotemporal structure of the extracellular DA field is preserved in receptor occupancy. Fast kinetics preserve the distinction between baseline and burst activity, whereas slow kinetics largely suppress it through temporal integration.

## Discussion

DA is often modeled as a temporally varying scalar signal that reflects changes in DAergic neuron activity. Although this abstraction has successfully contributed to our understanding of reinforcement learning and motivated behavior [2, 3, 5, 6], it neglects the spatial organization of extracellular DA signaling and the possibility that different tissue locations experience distinct DA signals. Using a three-dimensional reaction-diffusion model incorporating DAergic axonal geometry and receptor binding kinetics, we characterized the spatiotemporal structure of extracellular DA and the resulting D1R and D2R occupancy fields. Our results demonstrate that extracellular DA forms a spatially heterogeneous field whose local concentration regimes are organized by release-site geometry. Burst activity increased extracellular DA concentration and temporal variability throughout the tissue while reinforcing the impact of its release-site structure, rather than simply scaling the baseline field. Moreover, diffusion and reuptake introduced position-dependent temporal filtering, while receptor kinetics determined how strongly the spatial and temporal features of the extracellular DA field were preserved in receptor occupancy. Together, these findings suggest that DA signaling cannot be fully described by a single global concentration signal, but instead emerges as a structured spatiotemporal field that provides different local signals to downstream neurons.

Biophysical models of DA transmission have progressively incorporated more of the physiological mechanisms underlying extracellular DA signaling. Early models examined the spatial reach of individual release events, establishing the importance of diffusion and reuptake in determining local DA concentration profiles [31, 19]. Subsequent models extended this approach to larger tissue volumes containing multiple release sites, allowing the collective effects of DA release, diffusion, and clearance to be investigated [20, 32, 27, 21, 22]. In parallel, other models examined how extracellular DA fluctuations are translated into D1R and D2R occupancy, emphasizing the importance of receptor binding kinetics [33, 25]. Building on these approaches, our model incorporated anatomically constrained DAergic axonal arbors that determined both the spatial distribution of release sites and local DAT-mediated reuptake. This allowed us to investigate how the geometry of DAergic innervation shaped the extracellular DA field and how this field was reorganized during coordinated population bursts. Furthermore, by systematically comparing fast and slow receptor kinetic regimes, we characterized how the spatial and temporal structure of the extracellular DA field was transformed into D1R and D2R occupancy fields.

Advances in genetically encoded DA sensors have enabled measurements of extracellular DA signaling with unprecedented spatial and temporal resolution, providing new opportunities to investigate the spatial organization of DA transmission. Using two-photon imaging in dorsal striatal slices, Patriarchi et al. [16] demonstrated highly localized DA transients following electrical stimulation, including hotspots with estimated peak concentrations of 10–30 µM. More recent sensor developments have further improved the sensitivity of DA measurements, revealing spatially heterogeneous release events and local differences in DA signaling [34]. Importantly, Yee et al. [35] demonstrated that localized DA release can evoke spatially restricted D2R-mediated responses along the dendrites of striatal neurons, providing evidence that the spatial structure of extracellular DA signaling can have direct postsynaptic consequences. Together, these findings support the view that extracellular DA signaling is spatially heterogeneous and that this heterogeneity may be functionally relevant. Our model provides a complementary mechanistic account by showing how release-site geometry, diffusion, and reuptake collectively generate a structured extracellular DA field, and how coordinated bursts of DA neuron activity reorganize this field rather than simply producing a uniform increase in extracellular DA concentration.

An important uncertainty in modeling DA receptor occupancy concerns the binding kinetics of endogenous D1R and D2R. Earlier radioligand binding studies suggested relatively slow association and dissociation kinetics [36, 37], whereas more recent measurements [38] have motivated substantially faster kinetic estimates [22]. In particular, genetically encoded DA sensors provide rapid fluorescence responses to extracellular DA transients, although these sensors are engineered to optimize DA detection rather than reproduce the binding properties of wild-type receptors [16, 39]. Their fluorescence response kinetics therefore cannot be directly equated with the association and dissociation rates of endogenous receptors. Given this uncertainty, we compared fast and slow kinetic regimes and found substantial differences in the resulting receptor occupancy fields. Fast kinetics preserved much of the spatial and temporal structure of the extracellular DA field, including the distinction between baseline and burst activity, whereas slow kinetics strongly integrated DA fluctuations and reduced this distinction. Importantly, the influence of receptor kinetics extends beyond uncertainty about endogenous receptors. Pharmacological agonists can exhibit different binding kinetics, potentially altering the temporal and spatial characteristics of receptor occupancy. This may be particularly relevant for understanding the effects of DAergic medication in Parkinson’s disease.

These findings also have implications for computational theories of DA function. In reinforcement learning models, DA is often interpreted as a scalar reward prediction error signal that modulates learning across striatal circuits [3, 4, 5]. While this abstraction has been highly successful in explaining aspects of reward-related learning, growing experimental evidence has revealed considerable functional and anatomical heterogeneity across DAergic neuron populations [15, 13, 14]. Recent modelling work has suggested that DA heterogeneity may provide distinct teaching signals that could support learning of multidimensional outputs [23]. Our results identify biophysical conditions for this: the extracellular field preserves local differences at micrometre scales, and receptor kinetics determine how much of them reaches occupancy, with slow kinetics averaging them out. In our model these differences arise from release-site geometry rather than from differences in what individual DA neurons encode. Our results showed that even a coordinated increase in DA neuron activity generated spatially heterogeneous extracellular signals, with local differences in concentration and temporal dynamics that were further modified by receptor binding kinetics. Importantly, this heterogeneity occurred at spatial scales relevant to individual dendritic compartments, suggesting that different parts of the same striatal neuron may experience distinct DA signals. These findings complement theoretical accounts of DA function by identifying biophysical mechanisms that determine which aspects of DA neuron activity are available locally to striatal neurons. Moreover, recent experimental findings demonstrated that localized DA signals can engage distinct intracellular signaling pathways along dendrites [35], suggesting that the functional consequences of DA signaling may depend on both local extracellular dynamics and the downstream mechanisms through which they act.

Several limitations should be considered when interpreting our findings. First, our simulations focused on a local striatal volume of 100 × 100 × 100 µm³, allowing us to investigate DA signaling at spatial scales relevant to individual neuronal dendrites, but not larger-scale regional differences in DAergic innervation and signaling. Such regional differences have recently been demonstrated experimentally, including spatially distinct DA signals related to trajectory errors and cue value [40]. Future extensions could incorporate variations in axonal density, release-site organization, and DA neuron activity across striatal regions. Second, the model assumed constant extracellular diffusion properties, although extracellular volume fraction and tortuosity may vary across physiological and pathological conditions [41, 33]. Third, we examined D1R and D2R occupancy without explicitly modeling their spatial distribution on postsynaptic neurons or the intracellular signaling cascades triggered by receptor activation. Incorporating realistic dendritic morphologies, receptor localization, and downstream signaling mechanisms would help determine how the local differences in DA concentration and receptor occupancy identified here affect neuronal function. Finally, interactions with other neuromodulatory systems, particularly cholinergic regulation of DA release, could further influence the spatial and temporal organization of extracellular DA signaling.

In conclusion, our results demonstrated that extracellular DA signaling emerges from the interaction of DAergic axonal geometry, diffusion, and reuptake, generating a spatially structured field with distinct local concentration dynamics. Receptor binding kinetics further determined how these dynamics were transformed into D1R and D2R occupancy. Importantly, spatial heterogeneity occurred at scales relevant to individual neuronal dendrites, suggesting that even different compartments of the same neuron may experience distinct DA signals. Together, these findings provide a biophysical framework for understanding how DA signals are generated and transformed between neuronal release and postsynaptic receptor activation, complementing functional theories of DA signaling with a mechanistic account of its spatial and temporal organization.

## Acknowledgements

This work was funded by the Deutsche Forschungsgemeinschaft (DFG, German Research Foundation; Project Number 548712562).

Parts of the computations for this publication were performed on the HPC cluster Elysium at Ruhr University Bochum, funded by the DFG (INST 213/1055-1).

## Author contributions

C.A. conducted the simulations, performed the analyses, and wrote the manuscript. L.H. developed and implemented the computational model. A.K. supervised the development of the computational model and contributed to the revision of the manuscript. R.S. contributed to the writing and revision of the manuscript and provided supervision. All authors reviewed and approved the final version of the manuscript.

## Code and Data Availability

Three-dimensional reaction–diffusion simulations of dopamine diffusion and receptor binding were performed using a codebase written in C++ and Python. Data processing, statistical analyses, and figure generation were carried out in Python using NumPy and SciPy.

All code, simulation outputs, processed datasets, figures, and supplementary materials required to reproduce this work will be made publicly available upon publication.

## Materials and methods

### A geometry-grounded dopamine diffusion model

We developed a three-dimensional finite-difference model of extracellular [DA] dynamics solved with periodic boundary conditions (see Numerical implementation and initialisation). We constructed a cube of side length 100 *µm* of isotropic 1 *µm*^3^ voxels that samples a local dorsal striatal volume, comparable in size to the dendritic field of a single medium spiny neuron [28]. Within this extracellular volume, the spatiotemporal evolution of [DA] is governed by diffusion, release, DAT-specific reuptake, and a linear unspecific reuptake term:

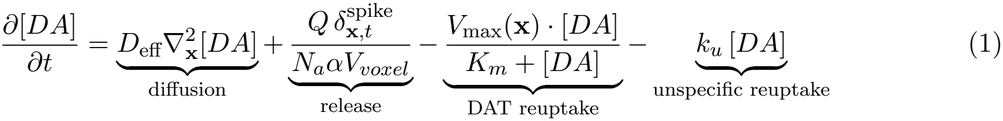

where *D*_eff_ = *D*_free_*/λ*^2^ is the effective diffusion coefficient corrected for tissue tortuosity *λ* [33, 41], *V*_max_(**x**) is the maximum rate of DAT-mediated reuptake at position **x**, *K_m_* is the half-saturation constant for DAT [42], and *k_u_* captures other clearance processes [19]. Release at varicosities is implemented probabilistically at each neuronal spike. When release occurs, a quantum of *Q* molecules is converted into an extracellular concentration using Avogadro’s number *N_A_*, the extracellular volume fraction *α* [41], and the voxel volume *V*_voxel_ = (Δ*x*)^3^ = 10*^−^*^15^ L. All physical parameters are listed in Table 1.

**Table 1:** Physical parameters of the extracellular dopamine model. Parameters specify the numerical discretisation, diffusion properties, release process, and reuptake kinetics used in all simulations.

| **Parameter** | **Symbol** | **Value** | **Reference** |
|---|---|---|---|
| Simulation volume | *L* | 100<sup>3</sup> µm<sup>3</sup> | Ejdrup et al. [22] |
| Spatial resolution | Δ*x* | 1 µm | Ejdrup et al. [22] |
| Temporal resolution | Δ*t* | 1 ms | Ejdrup et al. [22] |
| Extracellular volume frac. | *α* | 0.20 | Rice and Nicholson [41] |
| Free diffusion coeff. | *D*<sub>free</sub> | 760 *μ*m<sup>2</sup>/s | Nicholson [33] |
| Tortuosity | *λ* | 1.54 | Rice and Nicholson [41] |
| DAT *V*<sub>max</sub> | *V*<sub>max</sub> | 4.0 µM/s | Bergstrom and Garris [42] |
| DAT *K<sub>m</sub>* | *K<sub>m</sub>* | 0.21 µM | Bergstrom and Garris [42] |
| Unspecific reuptake rate | *k<sub>u</sub>* | 0.007 s<sup>−1</sup> | Rice and Cragg [19] |
| Release probability | *p*<sub>rel</sub> | 0.06 | Dreyer et al. [20] |
| Quantal size (mean) | *μ<sub>Q</sub>* | 3000 molecules | Pothos, Davila, and Sulzer [43] |
| Quantal size (std) | *σ<sub>Q</sub>* | 300 molecules | Pothos, Davila, and Sulzer [43] |

Three architectural choices configure the spatial geometry of release and clearance in a biologically grounded way. First, release sites (RS) are spatially organised by reconstructed DAergic axonal arbors rather than imposed as independent point sources. Each of the 100 nigrostriatal neurons innervating the simulated volume is endowed with a reconstructed axonal arbor grown using a branching random walk whose elongation probability, branching probability, branching angle, and target branch count are taken from single-axon morphology data [44, 46] (Table 2). Varicosities are placed along these arbors at an inter-synapse spacing of *d̄*_syn_ = 7.6 µm (Table 2), which yields an emergent synapse volume density of ∼0.104 µm*^−^*^3^, consistent with anatomical estimates of striatal DAergic innervation [45]. Second, *V*_max_(**x**) is spatially heterogeneous: it scales with the total axonal length passing through each voxel, capturing the co-localisation of DAT with axonal membranes [26]. The clearance landscape therefore co-varies with the release landscape by construction, since both originate from the same axonal geometry. Third, the DA neuron population comprises three biologically defined subpopulations (irregular, regular, and bursting) whose firing rates, interspike-interval statistics, and burst statistics are parameterised from *in vivo* recordings in freely moving rats [12] (Table 3). Together, these features define a spatially structured DA release and clearance landscape in which neuronal activity is transformed into local extracellular DA dynamics.

**Table 2:**
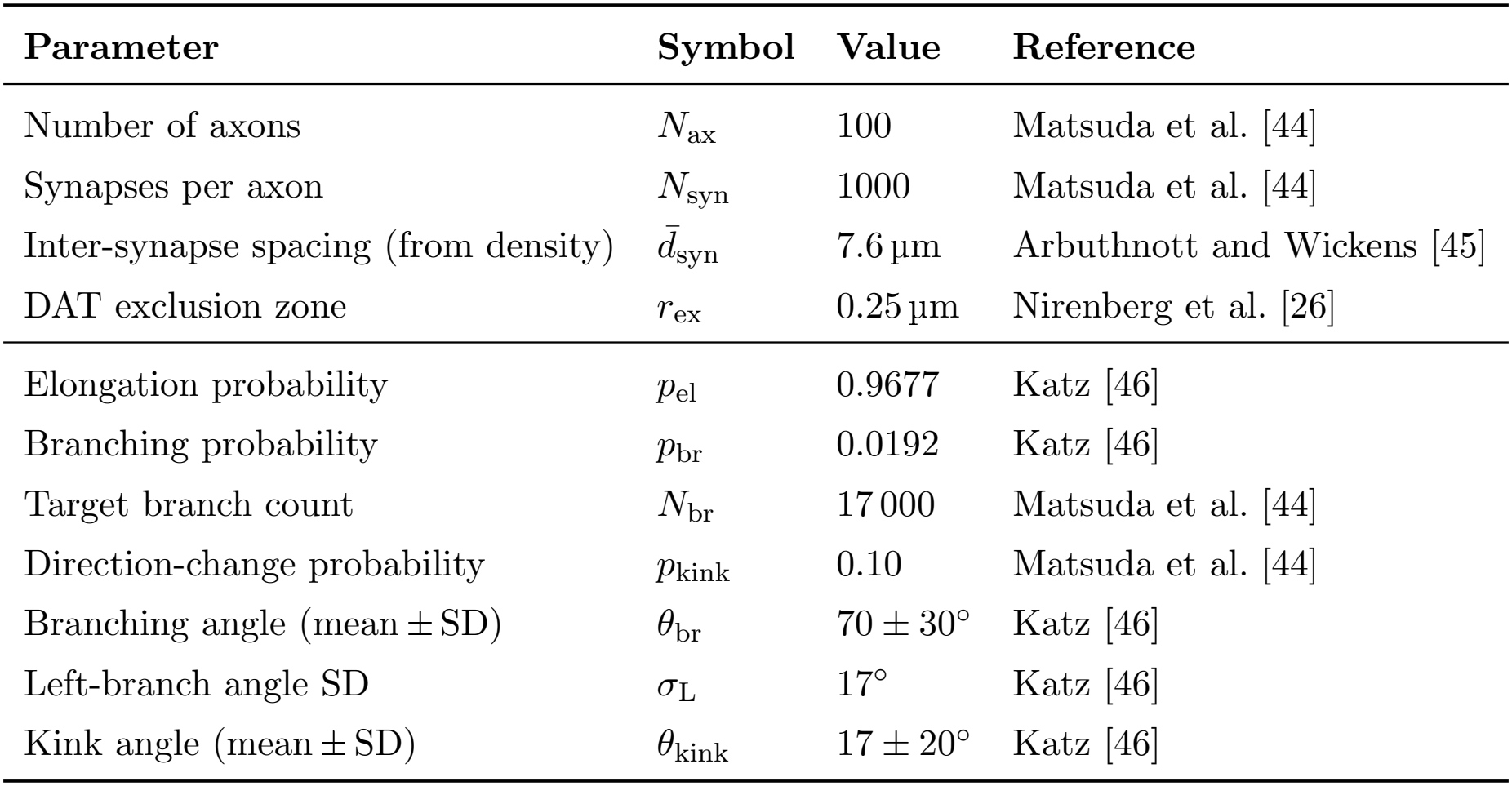
Parameters defining DAergic axonal morphology and release-site geometry. Axonal branching, varicosity spacing, and DAT distribution determine the spatial organization of dopamine release and clearance throughout the simulated tissue volume.

**Table 3:** Parameters defining DAergic neuronal population activity. Values based on *in vivo* recordings Hyland et al. [12]. Mean ± SD indicate the parameters of the distributions from which values were sampled for individual neurons or bursts. ISI, interspike interval; CV, coefficient of variation.

| **Population** | **ISI statistics** | **Fraction** | **Mean rate (Hz)** |
|---|---|---|---|
| Irregular | Gamma, *k* = 3 | 0.55 | 4.0 ± 0.8 |
| Regular | Normal, CV = 0.35 ± 0.15 | 0.25 | 4.0 ± 0.8 |
| Bursting | Gamma, *k* = 3 + spontaneous bursts | 0.20 | 4.0 ± 0.8 |
| *Spontaneous bursts (bursting population)* |  |  |  |
| Burst rate (Hz) |  |  | 0.82 ± 0.2 |
| Spikes per burst |  |  | 2.7 ± 0.5 |
| Intraburst frequency (Hz) |  |  | 22.5 ± 5.2 |
| *Induced burst (70% of neurons in each population)* |  |  |  |
| Spikes per burst |  |  | 3.0 ± 0.5 |
| Intraburst frequency (Hz) |  |  | 31.1 ± 8.0 |

**Table 4:** Receptor kinetic parameters for the fast and slow binding regimes. Fast kinetics were derived from genetically encoded dopamine sensor measurements, with EC_50_ values from the literature and *k*_off_ estimated from sensor kinetics [22, 39, 38]; *k*_on_ was calculated as *k*_off_ */*EC_50_. Slow kinetic parameters were taken from radioligand binding studies [25, 47, 48]. Receptor concentrations (*C*_max_) were derived from radioligand binding measurements corrected for membrane fraction [47, 48].

|  |  | **Fast kinetics** |  |  | **Slow kinetics** |  |  |
| **Receptor** | *C*<sub>max</sub> (µM) | EC<sub>50</sub> (µM) | *k*<sub>on</sub> (µM/s) | *k*<sub>off</sub> (s<sup>−1</sup>) | *K*<sub>*D*</sub> (µM) | *k*<sub>on</sub> (µM/s) | *k*<sub>off</sub> (s<sup>−1</sup>) |
|---|---|---|---|---|---|---|---|
| D1R | 1.60 | 1.000 | 19.5 | 19.5 | 1.667 | 0.005 | 0.00833 |
| D2R | 0.08 | 0.007 | 28.57 | 0.20 | 0.025 | 0.333 | 0.00833 |

### Receptor binding model

D1R and D2R were modeled as spatially fixed receptors that bind and release DA without diffusing through the tissue or altering the extracellular DA field through buffering. Simulations that included receptor buffering produced only minimal changes in [DA]. For each receptor type, the bound concentration [DXR] follows a bimolecular binding scheme,

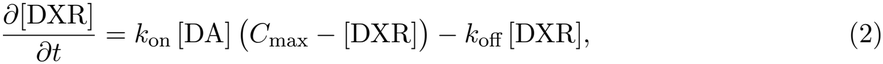

where *C*_max_ is the total receptor concentration, *C*_max_ − [DXR] the free receptor available for binding, and *k*_on_ and *k*_off_ the association and dissociation rate constants (Table 4). Two kinetic regimes were evaluated under identical conditions: a fast regime from genetically encoded biosensor fits and a slow regime from radioligand binding (Table 4).

### Numerical implementation and initialisation

Diffusion in the extracellular space was treated as diffusion in a porous medium and solved on a uniform cubic voxel grid with periodic boundary conditions. These boundary conditions embed the domain in a statistically equivalent neighbourhood and avoid artefacts from fixed or reflective boundaries. Equation 1 was integrated with a high-order finite-difference scheme, with the nonlinear reuptake term resolved iteratively at each time step; the numerical scheme and its validation are described in Hunger [27]. Before each simulation, the extracellular DA field was initialised close to the basal level (50 nM) and the receptor fields homogeneously at approximately their baseline steady-state occupancy; both were then allowed to settle for a period exceeding 10 minutes, so that DA and receptor dynamics reached a steady state before measurements and any spatial structure later appearing in occupancy reflects the extracellular field rather than the initial conditions.

### Control simulations

To separate the two roles of axonal geometry, we repeated the simulations with identical spike trains, receptor kinetics and analyses in two control conditions. In the homogeneous-reuptake condition, *V*_max_ was spatially uniform with the same total DAT capacity as in the full model, and release sites were unchanged. In the random-placement condition, reuptake was homogeneous and the same number of release sites was placed uniformly at random within the volume. Release-site geometry was compared by the distance of each voxel to the nearest release site, the number of release sites within 1 µm of each voxel, nearest-neighbour distances between release sites, and the number of distinct axons with release sites in 500 randomly placed cubes of 10 µm. Field statistics were compared on the log_10_ per-voxel temporal mean and variance in the baseline and burst windows. For homogeneous reuptake, voxels were compared one-to-one with the full model. For homogeneous reuptake, release sites are unchanged, so each voxel was compared with itself in the full model: per-voxel differences were grouped into 20 equally populated bins of the full-model value, and the median (line) and interquartile range across voxels (shading) were computed per bin. For random placement, voxels do not correspond between conditions, so the distributions were compared by their quantiles: the difference between the *q*-th percentiles of the two conditions was plotted against the percentile of the homogeneous-reuptake condition, giving a single curve without shading.

### Analysis windows and mean-variance representation

Unless otherwise specified, analyses compared a baseline epoch (*t* ∈ [−250, 0] ms) and a burst epoch (*t* ∈ [0, 250] ms). Although the DA field was simulated at 1 ms resolution, figure analyses were evaluated at 10 ms intervals, preserving receptor dynamics while reducing downstream computational load. For display, the population mean firing rate was estimated from spike trains using a causal exponential kernel with time constant *τ* = 50 ms,

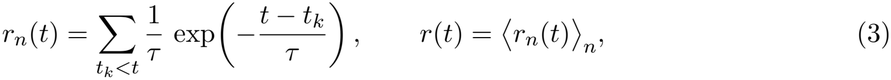

where *t_k_* are the spike times of neuron *n* and *r*(*t*) is the mean across neurons. The state of the field was summarised per voxel through the temporal mean and variance of [DA] within each epoch of duration *T*,

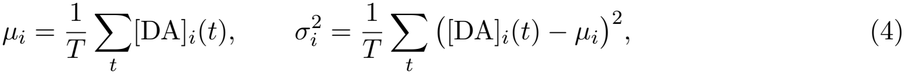

for voxel *i*, and voxels were visualised in a mean-variance representation in log_10_-log_10_ space for the baseline and burst epochs. The same per-voxel statistics were computed for D1R and D2R occupancy. In these representations, each condition’s voxel cloud is summarised by its median and 10th–90th percentile range along both axes. The baseline-to-burst transition was further characterized by per-voxel scatter of burst against baseline values; the relationship between epochs was summarised by total-least-squares (orthogonal) regression rather than ordinary least squares, since both axes are measured quantities subject to comparable variability. The fitted slope is the principal axis of the joint (baseline, burst) distribution, obtained from the eigendecomposition of its covariance matrix, and Pearson’s *r* is reported alongside as a measure of linear association.

Changes in the spread of the voxel distribution were quantified by the ratio of across-voxel standard deviations of the log_10_ statistic between epochs. As a reference for burst effects, the same statistics were computed for an earlier baseline epoch (*t* ∈ [−500, −250] ms) constructed identically to the baseline-to-burst pair.

### Release-site distance and density

Each voxel was assigned the Euclidean distance *d_i_* to its nearest RS using a *k*-d tree constructed from the RS coordinates. To account for the periodic boundary conditions of the simulation domain, RS coordinates were replicated across neighbouring periodic images before distance calculation. Voxels were classified into three spatial domains: proximal (*d_i_ <* 1 µm), intermediate (1 µm ≤ *d_i_ <* 2 µm), and distal (*d_i_* ≥ 2 µm).

Local RS density was defined as the number of release sites within a 1 µm radius around each voxel. These distance and density maps were used to stratify [DA] and receptor occupancy analyses, and to quantify the relationship between local innervation geometry and extracellular DA dynamics.

For the simulated axonal architecture, approximately 11% of voxels contained at least one RS, while 76% of voxels were located at 1 µm of the nearest RS, 13% at 2 µm, and only ∼0.04% at 3 µm. Among RS-containing voxels, ∼89% contained a single varicosity, ∼10% contained two varicosities, ∼1% contained three, and fewer than 0.001% contained five RS.

### Spatial correlation analyses

Spatial relationships between fields were quantified by Pearson’s *r* computed across all voxels on linear values. For receptor occupancy, correlations were computed between D1R and D2R occupancy snapshots at burst onset, the instantaneous [DA] field, the [DA] field averaged over the preceding 1 s, and the RS density map. To test whether burst activity changes the coupling of local [DA] to release-site geometry, the per-voxel mean [DA] of each epoch (early baseline, baseline, burst) was correlated with RS density. Because neighbouring voxels are not independent, nominal *p* values over 10^6^ voxels are not meaningful. Significance was therefore assessed with a spatial block bootstrap: in each of 2000 resamples, 1000 cubic blocks of 10 *µ*m were drawn with replacement, and all correlations reported in the text, including those between epochs in the mean-variance representation, were recomputed on the resampled voxels. A correlation was considered significant when its 95% confidence interval excluded zero; unless stated otherwise, all reported correlations were significant by this criterion. For the change in correlation between epochs, the same blocks were drawn for all epochs (paired bootstrap) and the difference was computed within each resample. To test whether this coupling depends on the number of release events averaged, the same correlation was computed for baseline windows of 250, 500, 750 and 1000 ms within the second preceding burst onset and related to the number of spikes in each window.

### Spatial power spectrum and cluster analysis

The spatial structure of the field was characterized in two complementary ways. First, the spatial power spectral density (PSD), *S*(*k*), was computed for each frame from the three-dimensional discrete Fourier transform, *c̃*(**k**), of the mean-subtracted field,

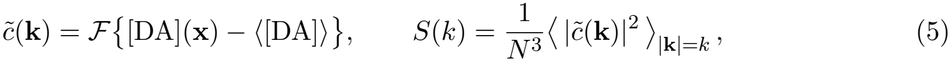

where *N* ^3^ is the number of voxels and the average runs over all wavevectors **k** = (*k_x_, k_y_, k_z_*) whose magnitude falls in a radial bin around *k* (40 linearly spaced bins between 0 and the Nyquist frequency, 0.5 µm*^−^*^1^). Because the simulated domain is periodic, the discrete Fourier transform introduces no edge discontinuities, and no spatial windowing was applied. Low *k* corresponds to broad spatial variations and high *k* to fine-scale structure (1*/k* is the length scale). Spectra were averaged across the frames of each analysis window, and the spectral slope was obtained by linear regression of log_10_ *S* on log_10_ *k* over all bins.

Second, the connectivity of suprathreshold DA domains was characterized by a threshold-sweep connected-component analysis. For each value in a set of concentration thresholds (values spaced logarithmically between 0.01 µM and 100 µM), the field was binarised and connected components of above-threshold voxels were labelled using face connectivity (6-connectivity in three dimensions). Connected clusters were identified as face-connected sets of suprathreshold voxels, with periodic boundary conditions so that clusters crossing the domain boundary were counted once, and for each distance class we counted the clusters containing at least one voxel of that class, separately for each epoch, averaging across frames.

### Temporal power spectrum and frame-to-frame correlation

Temporal structure was analysed per distance class. The temporal power spectral density was estimated by sampling up to 5000 voxels per class and applying Welch’s method to each sampled voxel’s [DA] time series within an epoch (10 ms sampling; one 26-sample segment per voxel, frequency resolution ≈3.9 Hz), averaging spectra across voxels; receptor spectra were computed identically. The temporal stability of the spatial pattern was quantified by the frame-to-frame Pearson correlation between successive field snapshots separated by *δt* = Δ*t*,

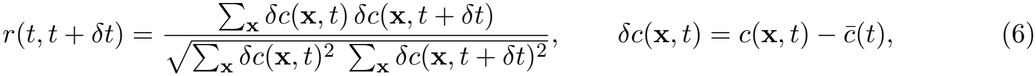

computed within each distance class on up to 5000 voxels per class. For the computation of the mean frame-to-frame coherence, correlations were averaged separately over two epochs: a pre-burst epoch spanning from 1 s before burst onset to burst onset, and a burst epoch spanning from burst onset to 150 ms after burst onset.

