## Supplementary Material for "Release geometry and receptor kinetics shape spatiotemporal striatal dopamine signaling"

### S1 Supplementary Figures

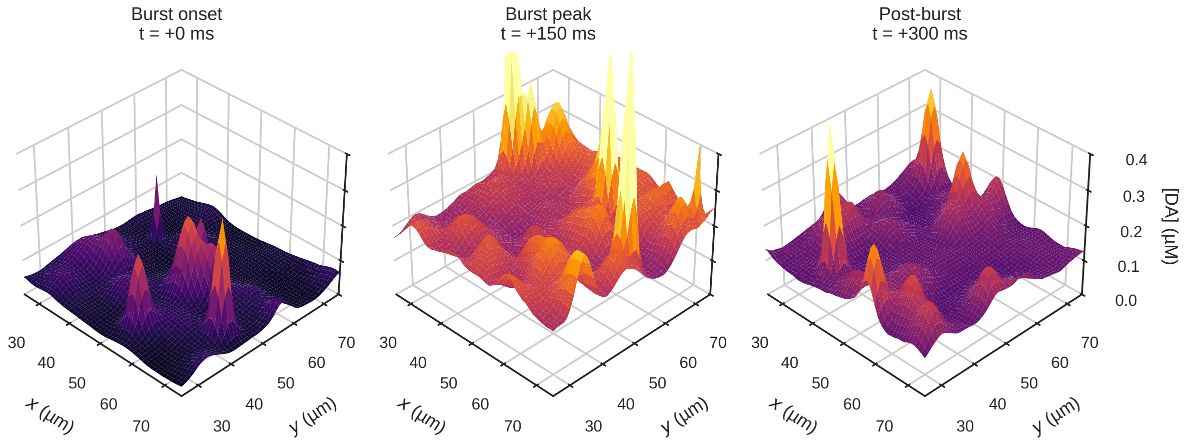



Supplementary Figure 1: **Spatial structure of a single slice across representative temporal stages.** Snapshots of the same spatial slice at burst onset, burst peak, and the post-burst period illustrate the evolution of the extracellular dopamine ([DA]) field. Burst activity produces a global increase in [DA] while preserving a spatially heterogeneous landscape. The spatial pattern evolves continuously over time, with transient local features emerging and dissipating throughout the burst.

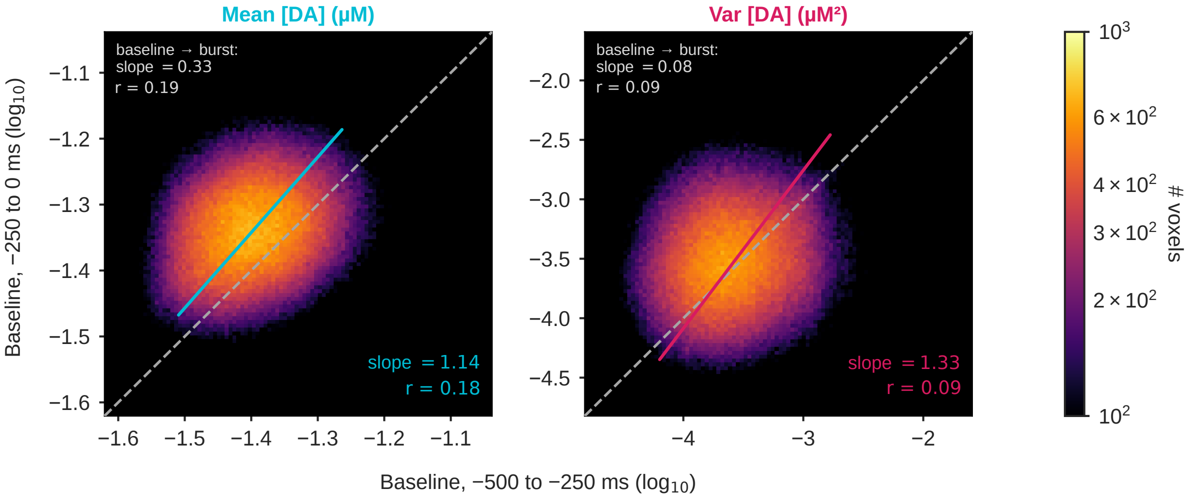


Supplementary Figure 2: **Comparison of two consecutive baseline windows.** Per-voxel mean (left) and variance (right) of [DA] in the baseline window ($-250$ to 0 ms) versus the preceding window ($-500$ to $-250$ ms); dashed line, identity; solid line, orthogonal regression (grey values, baseline versus burst). Correlations are as weak as between baseline and burst (mean, $r = 0.18$; variance, $r = 0.09$).

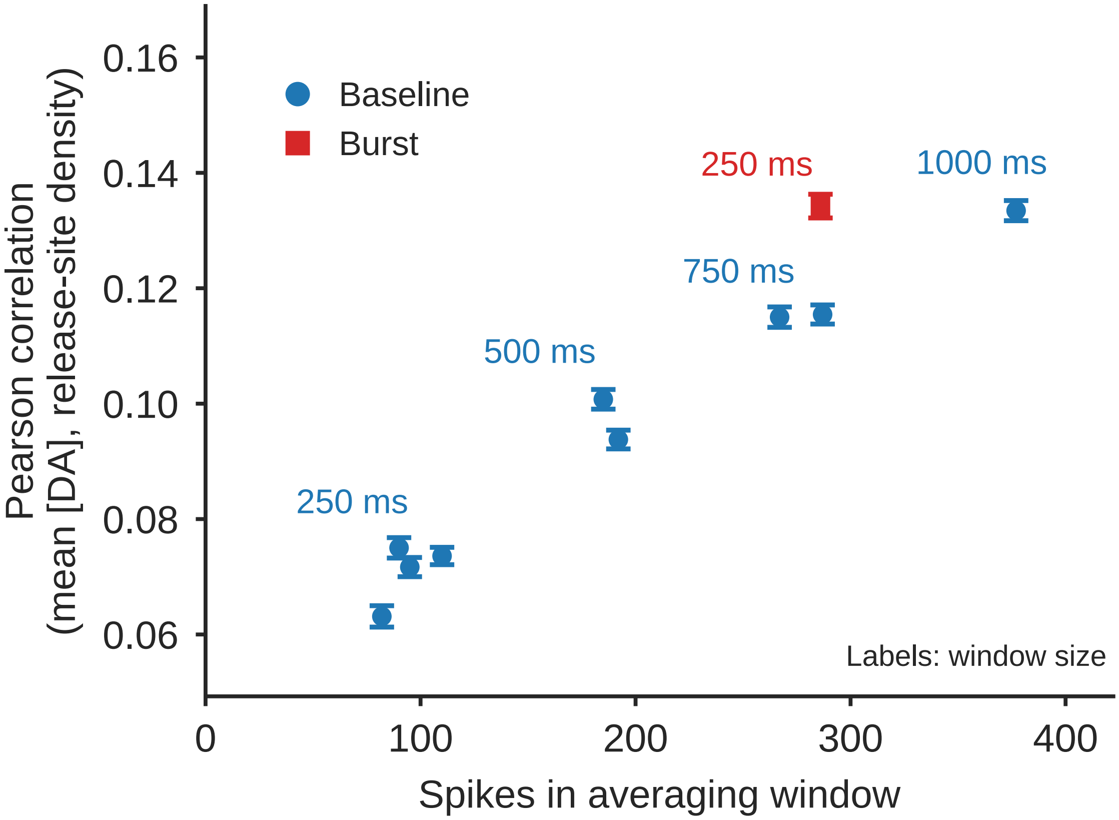


Supplementary Figure 3: **Coupling of mean [DA] to release-site density versus averaging window.** Pearson correlation between per-voxel mean [DA] and release-site density for baseline windows of 250, 500, 750 and 1000 ms within the second preceding burst onset (blue circles; labels, window size) and for the 250 ms burst window (red square), plotted against the number of spikes in each window. Error bars, SD of a paired spatial block bootstrap (10 µm blocks, 2000 resamples). All windows fall on a common trend, so the stronger coupling during the burst reflects the larger number of release events per window.

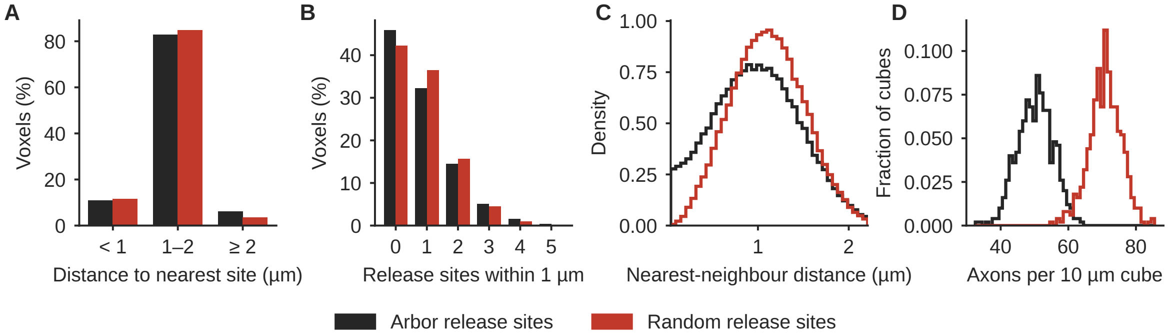



Supplementary Figure 4: **Release-site geometry with arbor-based and random placement.** Release sites placed along the reconstructed axonal arbors (black) compared with release sites placed at random (red). (**A**) Percentage of voxels by distance to the nearest release site. (**B**) Percentage of voxels by number of release sites within 1 µm (axis truncated at 5). (**C**) Nearest-neighbour distances between release sites. (**D**) Number of distinct axons in a 10 µm cube (500 randomly placed cubes). Random placement leaves the distance of voxels to release sites almost unchanged, but release sites are less clustered and each region receives release from substantially more axons.

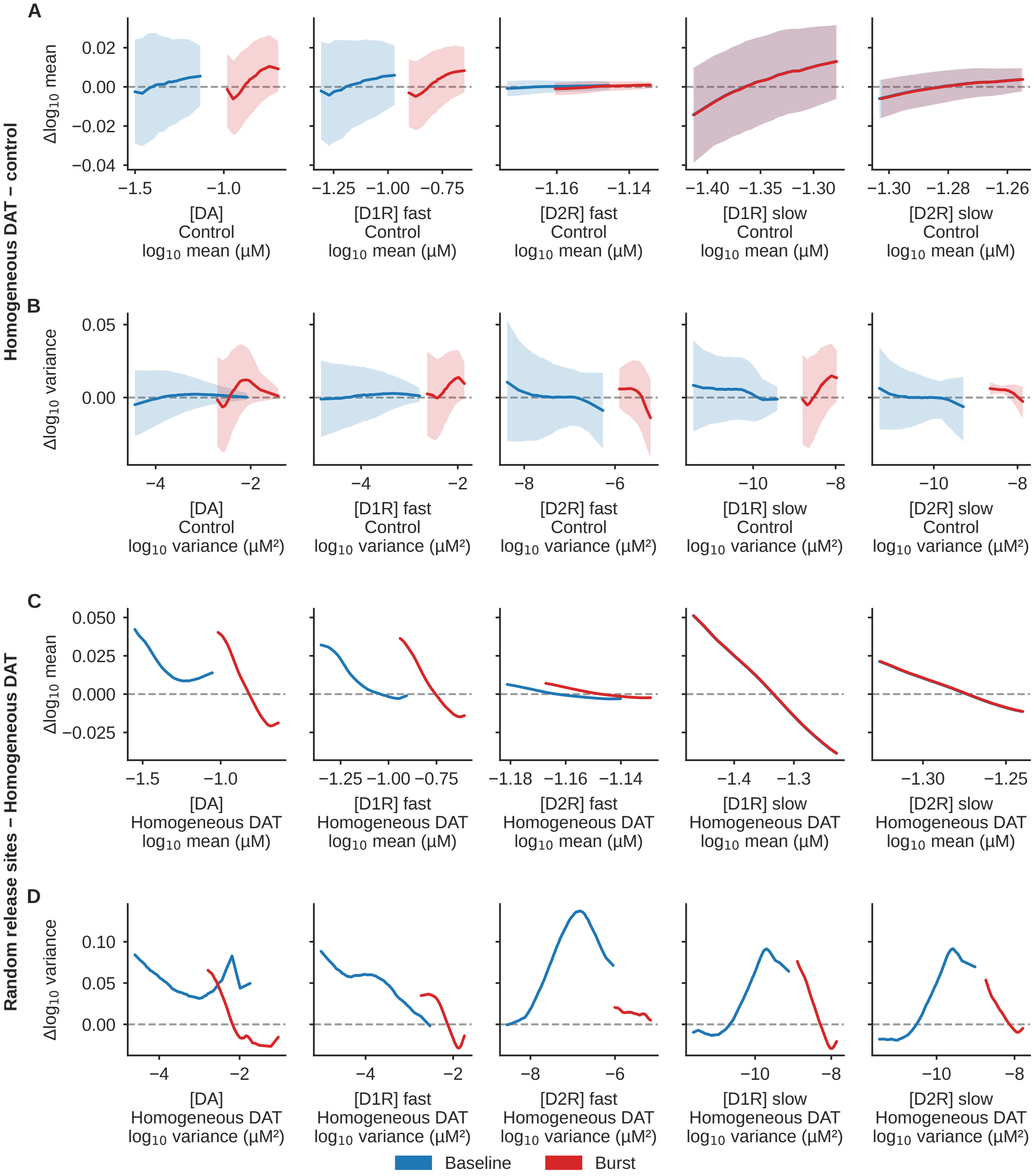


Supplementary Figure 5: **Effect of homogeneous reuptake and random release-site placement on the dopamine and receptor fields.** Differences in per-voxel temporal mean (**A**, **C**) and variance (**B**, **D**) of [DA] and of D1R and D2R occupancy under fast and slow kinetics (columns), in $\log_{10}$ units, during baseline (blue) and burst (red). (**A**, **B**) Homogeneous DAT minus control (heterogeneous DAT). Release sites are identical, so voxels are compared one-to-one: line, median difference in 20 quantile bins; shading, interquartile range across voxels. Homogeneous reuptake increased values in voxels with initially high values (close to release sites) and decreased them in voxels with initially low values (far from release sites), thereby accentuating differences between distance classes. (**C**, **D**) Random release sites minus axonal release sites, both with homogeneous DAT. Release sites differ, so voxels do not correspond and distributions are compared by their quantiles (shift function): x, $q$-th percentile of the homogeneous-DAT condition; y, difference between the $q$-th percentiles of the two conditions. Random placement increased the lowest values and decreased the highest values, compressing the distributions and producing more homogeneous fields. Dashed lines indicate zero difference.

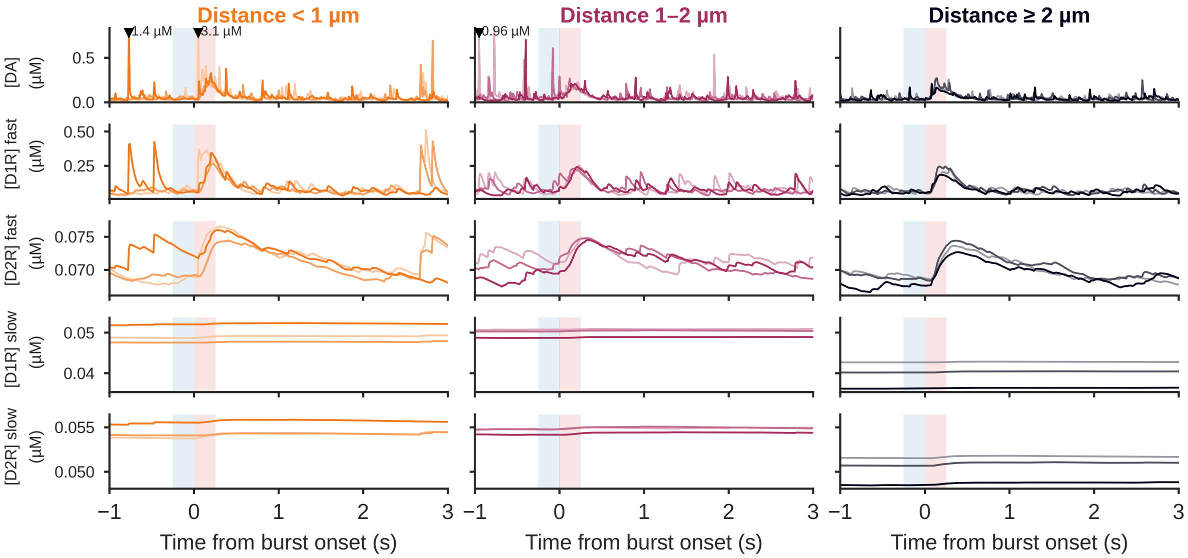



Supplementary Figure 6: **Single-voxel [DA] and receptor occupancy traces.** [DA] and D1R and D2R occupancy under fast and slow kinetics (rows) for three voxels per distance class (columns), drawn at random within each class and overlaid in light to dark shades; the same voxels are shown in every row. All values are absolute concentrations (µM); peaks are clipped. Shading marks the baseline (blue) and burst (red) windows.

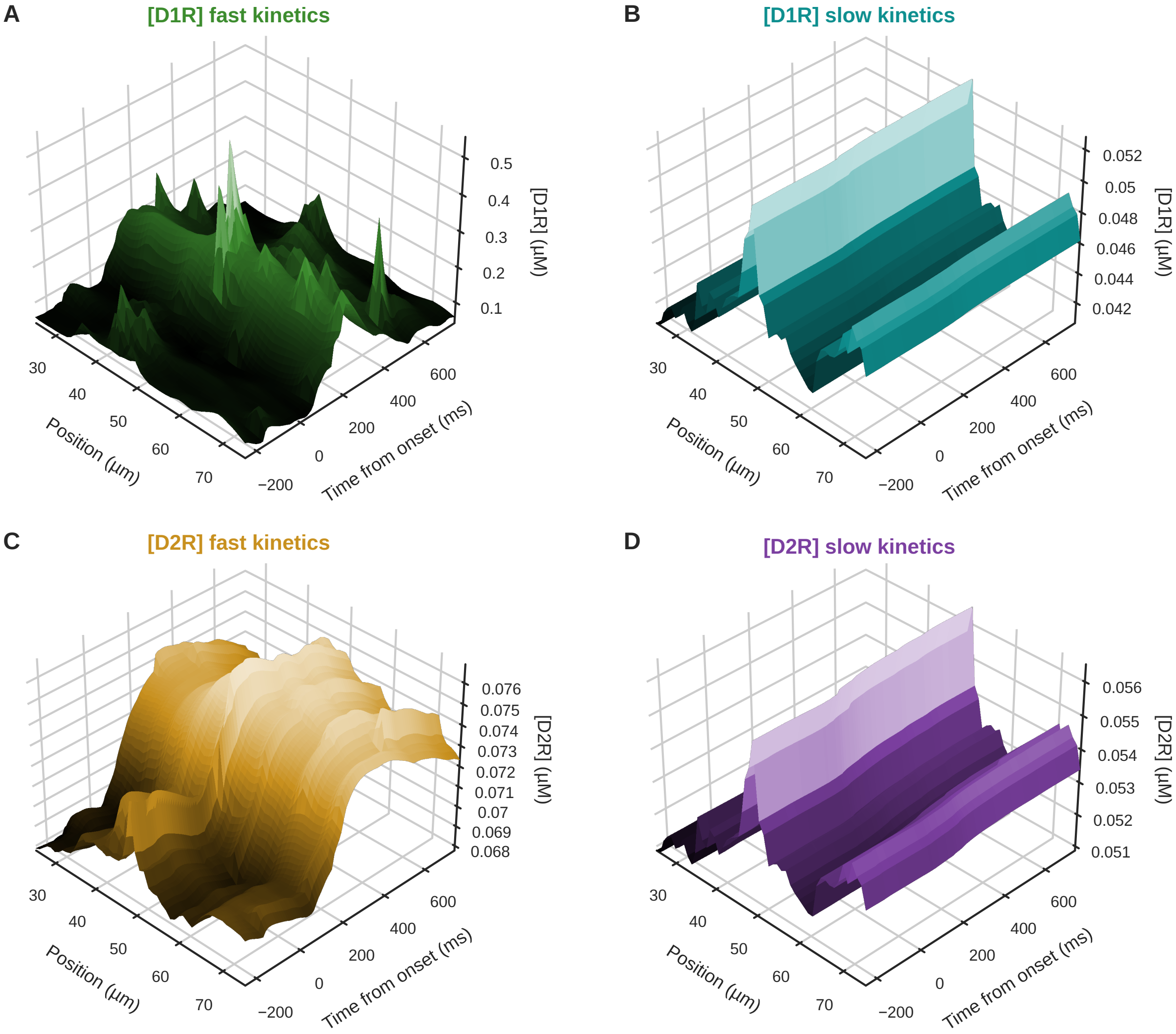


Supplementary Figure 7: **Spatiotemporal occupancy landscapes.** D1R (**A**, **B**) and D2R (**C**, **D**) occupancy under fast (**A**, **C**) and slow (**B**, **D**) kinetics, from $-250$ to $+750$ ms around burst onset. Fast D1R tracks release events; fast D2R recovers slowly; slow kinetics produce persistent ridges.

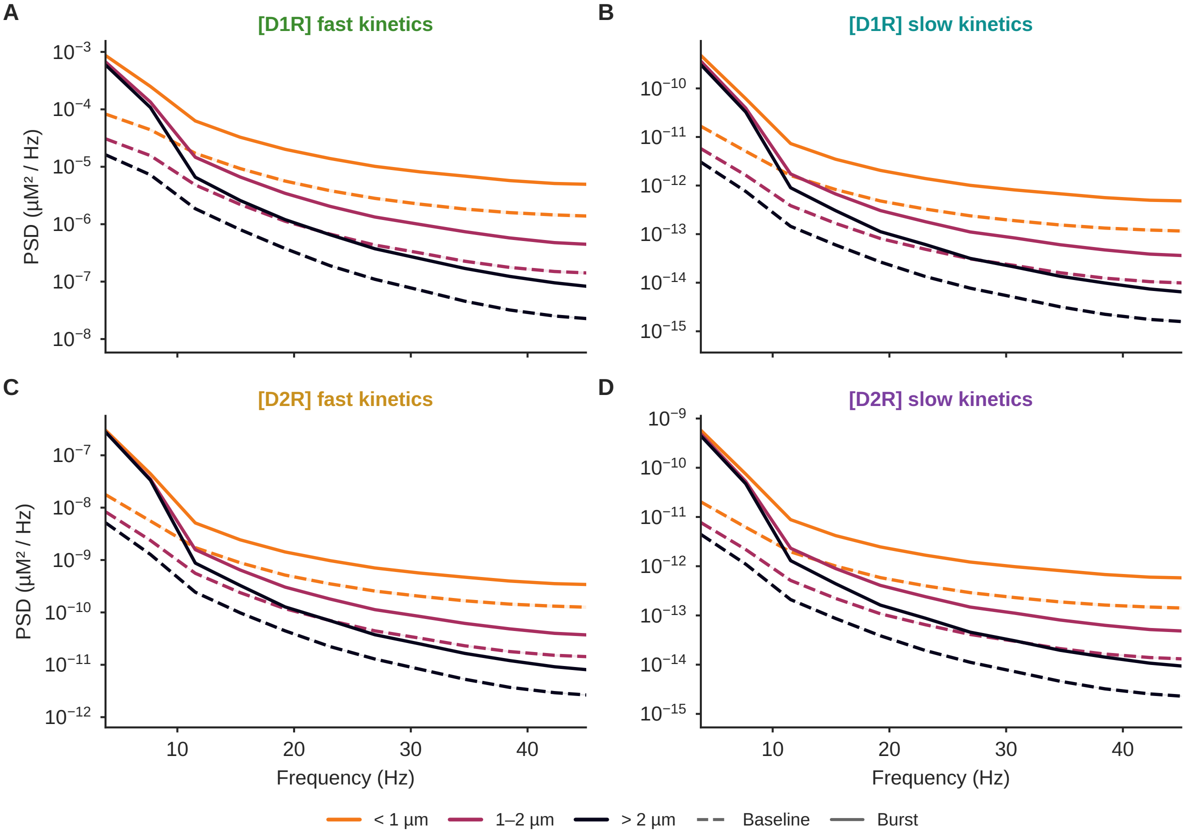


Supplementary Figure 8: **Receptor binding acts as a low-pass filter.** Temporal power spectra of receptor occupancy of D1R (**A**, **B**) and D2R (**C**, **D**) under fast (**A**, **C**) and slow (**B**, **D**) kinetics by distance to the nearest release site, during baseline (dashed) and burst (solid).

### S2 Supplementary Tables

Supplementary Table 1: **Statistics of the control (heterogeneous DAT), homogeneous DAT and random release site (RS) simulations.** Same spike trains, kinetics and parameters in all conditions. Burst vs baseline: orthogonal slope / Pearson $r$ of the $\log_{10}$ per-voxel statistic. All correlations significant (95% spatial block-bootstrap CI excluding zero) except †.

| | **Control** | **Homogeneous DAT** | **Random RS** |
| --- | --- | --- | --- |
| *Extracellular [DA]* | | | |
| Mean [DA] at baseline (nM) | 49.0 | 49.4 | 50.9 |
| Burst vs baseline, mean: slope / $r$ | 0.33 / 0.19 | 0.51 / 0.32 | 0.22 / 0.14 |
| Burst vs baseline, variance: slope / $r$ | 0.08 / 0.09 | 0.09 / 0.11 | 0.05 / 0.05 |
| SD ratio burst/baseline, mean / variance | 0.77 / 0.57 | 0.79 / 0.58 | 0.74 / 0.57 |
| Shift burst−baseline ($\log_{10}$), mean / variance | 0.48 / 1.19 | 0.48 / 1.20 | 0.48 / 1.17 |
| $r$ with RS density, baseline / burst | 0.07 / 0.13 | 0.09 / 0.15 | 0.07 / 0.11 |
| Spatial PSD slope, baseline / burst | −0.96 / −1.34 | −1.05 / −1.46 | −0.99 / −1.15 |
| *Fast receptor kinetics* | | | |
| D1R burst vs baseline, mean: slope / $r$ | 0.420 / 0.300 | 0.551 / 0.431 | 0.282 / 0.227 |
| D1R burst vs baseline, variance: slope / $r$ | −0.018 / −0.042 | −0.005 / −0.012† | −0.036 / −0.087 |
| D2R burst vs baseline, mean: slope / $r$ | 0.926 / 0.839 | 0.934 / 0.894 | 0.895 / 0.813 |
| D2R burst vs baseline, variance: slope / $r$ | −0.083 / −0.234 | −0.086 / −0.243 | −0.096 / −0.300 |
| $r$ with instantaneous [DA], D1R / D2R | 0.10 / 0.04 | 0.11 / 0.05 | 0.08 / 0.03 |
| $r$ with 1 s mean [DA], D1R / D2R | 0.20 / 0.45 | 0.25 / 0.50 | 0.19 / 0.45 |
| *Slow receptor kinetics* | | | |
| D1R burst vs baseline, mean: slope / $r$ | 1.000 / >0.9999 | 1.000 / >0.9999 | 1.000 / >0.9999 |
| D1R burst vs baseline, variance: slope / $r$ | 0.040 / 0.079 | 0.058 / 0.106 | 0.025 / 0.058 |
| D2R burst vs baseline, mean: slope / $r$ | 1.001 / 0.9998 | 1.000 / 0.9999 | 1.000 / 0.9998 |
| D2R burst vs baseline, variance: slope / $r$ | 0.007 / 0.014† | 0.004 / 0.009† | −0.001 / −0.001† |
| SD ratio burst/baseline, variance, D1R / D2R | 0.42 / 0.40 | 0.44 / 0.40 | 0.37 / 0.35 |
| $r$ with instantaneous [DA], D1R / D2R | 0.03 / 0.03 | 0.04 / 0.04 | 0.03 / 0.03 |
| $r$ with 1 s mean [DA], D1R / D2R | 0.28 / 0.28 | 0.36 / 0.36 | 0.25 / 0.25 |
| $r$ with RS density, D1R / D2R | 0.43 / 0.41 | 0.37 / 0.35 | 0.40 / 0.39 |
| $r$(D1R, D2R) | 0.99 | 0.99 | 0.99 |

### S3 Supplementary Movies

#### Movie S1. Spatiotemporal evolution of the extracellular dopamine field

Three-dimensional visualization of extracellular dopamine concentration over 1 s of simulation time with a temporal resolution of 1 ms. The movie illustrates the dynamic interplay between dopamine release, diffusion, and DAT-mediated clearance within the reconstructed axonal geometry. The simulation begins in the baseline state, followed by a burst event at the midpoint of the simulation, after which the extracellular dopamine field gradually returns toward the baseline state. The evolving dopamine landscape reveals persistent spatial heterogeneity. During the burst, dopamine concentration increases throughout the simulated volume. Colour indicates extracellular dopamine concentration.
